# Genomic structure and evolutionary diversification of human CROCC gene family

**DOI:** 10.64898/2026.12.17.774806

**Authors:** Yosuke Nakano, Yu Hayashi, Ikuo K. Suzuki

## Abstract

Gene family expansion through segmental duplication has contributed to the evolution of hominid genomes. In primates, repeated duplication of CROCC has given rise to several paralogs, including CROCCP2, which has been implicated in human cortical development. However, how individual members of the CROCC gene family have diverged in genomic structure and coding potential remains poorly understood. We compared two human genome assemblies and one each for chimpanzee and gorilla, identifying 6–10 CROCC-related loci per assembly. Although CROCCP2 and CROCCP4 were present in all three species, the two paralogs shared a composite genomic structure only in the human assemblies examined. This structure included two segments homologous to distant regions of chromosome 3, whose common order and spacing suggest that they underwent duplication together. Despite differences in genomic structure, human and chimpanzee CROCCP2 loci retained nearly the entire sequence of a candidate regulatory element upstream of parental CROCC and had predicted open reading frames of the same length. The predicted amino acid sequences of human CROCCP2 copies exhibited both features distinguishing them from their nonhuman counterparts and variation among human copies. Our findings suggest that features characteristic of the human lineage can emerge through the continued diversification of duplicated genes present in other hominids.

## Introduction

Gene duplication has contributed to genetic and functional diversity during human evolution^1^. Experimental studies have established roles for human-specific duplicates such as SRGAP2C, ARHGAP11B, and members of the NOTCH2NL family in cortical development^2–5^. The evolution of these genes illustrates how partial duplication, genomic rearrangement, and nucleotide substitutions can alter gene structure and protein function^4,6,7^. Duplicated genes shared by humans and other hominids may also have acquired features characteristic of the human lineage after these species diverged.

In the CROCC gene family, copy number variation within humans complicates efforts to trace such changes across species. The parental gene, CROCC (ciliary rootlet coiled-coil), encodes rootletin, a major structural component of the ciliary rootlet. Rootletin contributes to the long-term stability of sensory cilia and to centrosome cohesion^8–10^. In a survey of human gene expansions, Soto et al.^11^ found that high and variable copy numbers complicated the assignment of CROCC and CROCCP2 to gene families. In a human pangenome analysis, Ren et al.^12^ identified zero to seven CROCCP2 copies per haplotype. Comparing CROCC paralogs across species therefore requires distinguishing individual copies within each genome.

Among the CROCC paralogs, CROCCP2 has been implicated in human cortical development. Van Heurck et al.^13^ reported that human CROCCP2 is highly expressed in the fetal cerebral cortex and is predicted to encode a 111-amino-acid protein corresponding to part of the coiled-coil domain of rootletin. They showed that CROCCP2 promotes the expansion of cortical progenitors, particularly basal progenitors, by modulating ciliary dynamics and mTOR signaling. The chimpanzee genome also contains sequences that could encode proteins similar to human CROCCP2, yet the authors detected no CROCCP2 expression in chimpanzee cortical organoids^13^. The use of fetal tissue and organoids limits direct comparisons of expression between species. These observations nevertheless provide a rationale for comparing the CROCCP2 coding sequence and flanking DNA that may regulate its expression.

Across the CROCC family, little is known about how segments of the parental gene are combined with flanking DNA at individual duplicated loci. It is also unclear how these arrangements relate to the retention of candidate regulatory sequences and to the coding potential of each copy. For paralogs shared by humans and other hominids, we asked which structural and sequence features are conserved across species and which distinguish human copies from their nonhuman counterparts. We also asked to what extent differences observed between species are shared among human copies.

Telomere-to-telomere (T2T) genome assemblies now enable detailed comparisons of complex duplicated regions that were difficult to resolve in earlier reference genomes^14–16^. We used two human assemblies (GRCh38 and T2T-CHM13) and the chimpanzee and gorilla T2T assemblies to compare the genomic structures and predicted open reading frames (ORFs) of individual CROCC-related loci. Of the four assemblies, only the two human assemblies contained a composite genomic structure shared by CROCCP2 and CROCCP4. Human and chimpanzee CROCCP2 loci retained nearly the full length of a candidate regulatory sequence upstream of parental CROCC and had predicted ORFs of the same length, whereas predicted amino acid sequences varied both among species and among human copies.

## Results

### Part 1. Copy number and parental exon retention vary across CROCC paralogs and genome assemblies

#### Four genome assemblies contain a total of 33 CROCC-related loci of six types

We identified a total of 33 CROCC-related loci across the four genome assemblies, with 6 in human GRCh38, 9 in human T2T-CHM13, 10 in the chimpanzee T2T assembly, and 8 in the gorilla T2T assembly (Figure 1A and B, Supplementary Table S2). Within each assembly, we counted each distinct genomic locus as one copy and assigned it to one of six types corresponding to the parental gene CROCC (Parent) or one of its five paralogs, CROCCP1–CROCCP5 (P1–P5). Classification was based on the combination, order, and relative positions of genomic segments matching exons of the GRCh38 reference transcripts (Figure 1A–C, Supplementary Table S1).

**Figure 1.**
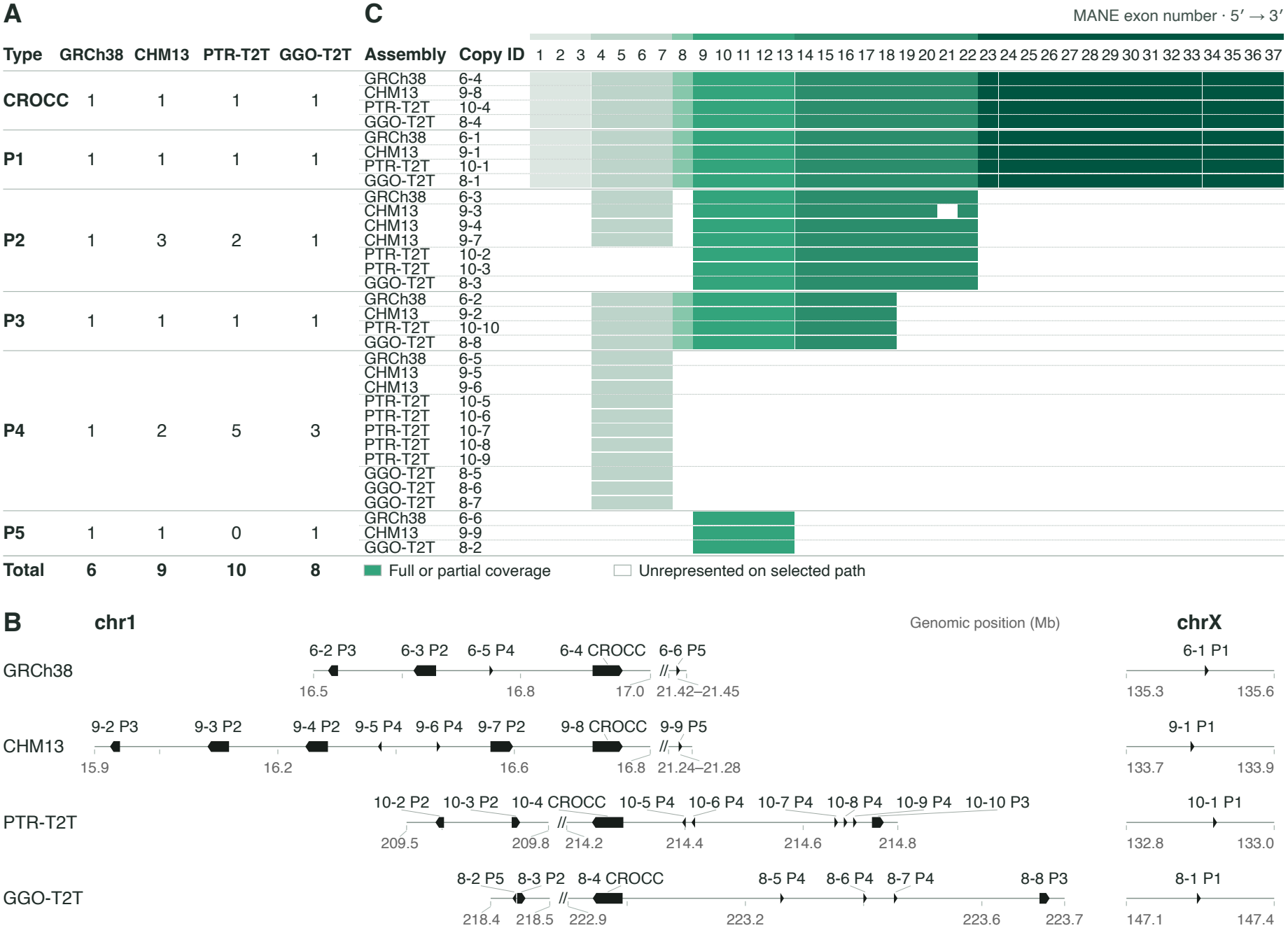
Copy number, chromosomal distribution, and parental exon retention in the CROCC gene family. **A.** Copy number by locus type in two human assemblies (GRCh38 and T2T-CHM13 [CHM13]), chimpanzee (PTR-T2T), and gorilla (GGO-T2T). Each distinct locus counts as one copy. CROCC denotes the parental gene and P1–P5 denote CROCCP1–CROCCP5. **B.** Arrows show the genomic span and orientation of sequences homologous to parental exons at each locus. Labels give the Copy ID and locus type. Spans shorter than 6 kb are drawn as 6 kb, centered on their true midpoints. Double slashes mark omitted intervals. **C.** Rows correspond to the 33 loci and columns to the 37 exons of the GRCh38 CROCC MANE Select transcript. Colored cells indicate full or partial exon coverage by the selected alignments. Shades of green distinguish exon groups. White cells indicate that no corresponding sequence was recovered and do not necessarily imply a deletion.

We next compared patterns of parental CROCC exon retention among paralogs and across assemblies. We numbered the 37 exons of the GRCh38 CROCC MANE Select transcript E1–E37 from 5′ to 3′ and scored an exon as retained if a selected alignment covered all or part of it (Figure 1C and Figure S1). At duplicated loci, the exon numbers refer to the corresponding genomic sequences.

Because sequences homologous to E4–E7 can also occur within P2 and P3 loci, we counted a match to the CROCCP4 reference transcript as a standalone P4 copy only if it lay outside both types of loci. Under this definition, P2 and P4 accounted for the entire difference in copy number between the human assemblies, with two more P2 loci and one more standalone P4 locus in T2T-CHM13 than in GRCh38 (Figure 1A and B).

#### CROCCP1 retains sequences from all 37 parental exons without the parental intron structure

Each of the four genome assemblies contained a single parental CROCC locus on chromosome 1. We first asked whether any of the duplicated copies retained sequences homologous to all 37 exons of the parental gene. In all four assemblies, CROCCP1, located on the X chromosome, was the only paralog that met this criterion (Figure 1B and C, Figure S1).

Despite retaining sequences corresponding to all 37 parental exons, CROCCP1 differed from the parental gene in genomic structure. At the parental CROCC locus, the 37 exons were separated by introns and spanned 50.5–53.1 kb (Figure S1B and Supplementary Table S2). At the CROCCP1 locus, the corresponding sequences spanned approximately 6.6 kb and lacked the intervening introns (Figure S2). This organization is consistent with retroposition of a CROCC transcript.

In all four assemblies, the remaining duplicated copies were located on chromosome 1 and retained sequences homologous to only a subset of the 37 parental exons (Figure 1B and C).

#### Copy number and chromosomal distribution of CROCCP3, CROCCP5, and CROCCP4

The duplicated copies on chromosome 1 belonged to four paralog types (P2–P5). Among these, only CROCCP3 was present as a single copy in every assembly (Figure 1A). In each case, CROCCP3 retained sequences homologous to E4–E18 and marked one end of the interval spanned by the CROCC-related loci on chromosome 1 (Figure 1B and C).

In both human assemblies and the gorilla assembly, a single CROCCP5 locus marked the opposite end of this interval. In each of these assemblies, CROCCP5 retained sequences homologous to E9–E13. We detected no CROCCP5 locus in the chimpanzee assembly (Figure 1A–C). In both human assemblies, the nearest family member to CROCCP5 was the parental CROCC gene, approximately 4.5 Mb away. In the gorilla assembly, CROCCP5 (8-2) and its nearest family member, CROCCP2 (8-3), were approximately 3.1 kb apart (Figure 1B and Supplementary Table S2).

Unlike CROCCP3 and CROCCP5, CROCCP4 and CROCCP2 each occurred in multiple copies in some assemblies. We identified one standalone CROCCP4 locus in GRCh38, two in T2T-CHM13, five in chimpanzee, and three in gorilla (Figure 1A and B). Across the four assemblies, all 11 standalone CROCCP4 loci retained the same subset of parental exon sequences (E4–E7), spanning 728–729 bp from the first to the last aligned base (Figure 1C and Supplementary Table S2).

#### Human CROCCP2 loci share an E4–E7 segment with CROCCP4

We next focused on CROCCP2, which has been implicated in neural progenitor proliferation during human cortical development^13^. We identified one CROCCP2-related locus in GRCh38 and three in T2T-CHM13. The copy number in T2T-CHM13 matched that reported by Ren et al.^12^. We also identified two CROCCP2-related loci in the chimpanzee assembly and one in the gorilla assembly (Figure 1A and B).

Given the presence of CROCCP2-related loci in all three species, we asked whether they retained the same set of parental exon sequences. All seven loci across the four assemblies shared a region spanning E9–E22 of the parental CROCC gene (Figure 1C and Figure S1). At one T2T-CHM13 locus (9-3), however, the selected alignments did not include E21. The pattern of exon retention upstream of E9 differed among species. All four CROCCP2-related loci across the two human assemblies retained additional sequences homologous to E4–E7, whereas we detected no corresponding segment at either chimpanzee locus or at the gorilla locus.

The presence of E4–E7 at human CROCCP2 loci prompted us to compare them with CROCCP3, which retained sequences homologous to E4–E18 in all four assemblies. Whereas CROCCP3 retained E8 between E7 and E9, we detected no sequence homologous to E8 at any human CROCCP2 locus (Figure 1C and Figure S1). Human CROCCP2 loci retained the same set of parental exon sequences upstream of E9 (E4–E7) as standalone CROCCP4 loci (Figure 1C).

### Part 2. Human CROCCP2 and CROCCP4 loci share a composite genomic structure

#### The E7–E9 interval spans approximately 23 kb at human CROCCP2 loci

We next asked whether the similarity between human CROCCP2 and standalone CROCCP4 extended beyond E4–E7. In both human assemblies, every CROCCP2 locus shared sequences with standalone CROCCP4 loci upstream of E4 and downstream of E7 (Figure 2A and Figure S3). This P4-like region was followed by the E9–E22 region common to CROCCP2 in all three species. We refer to these human loci as composite P4–P2 loci.

**Figure 2.**
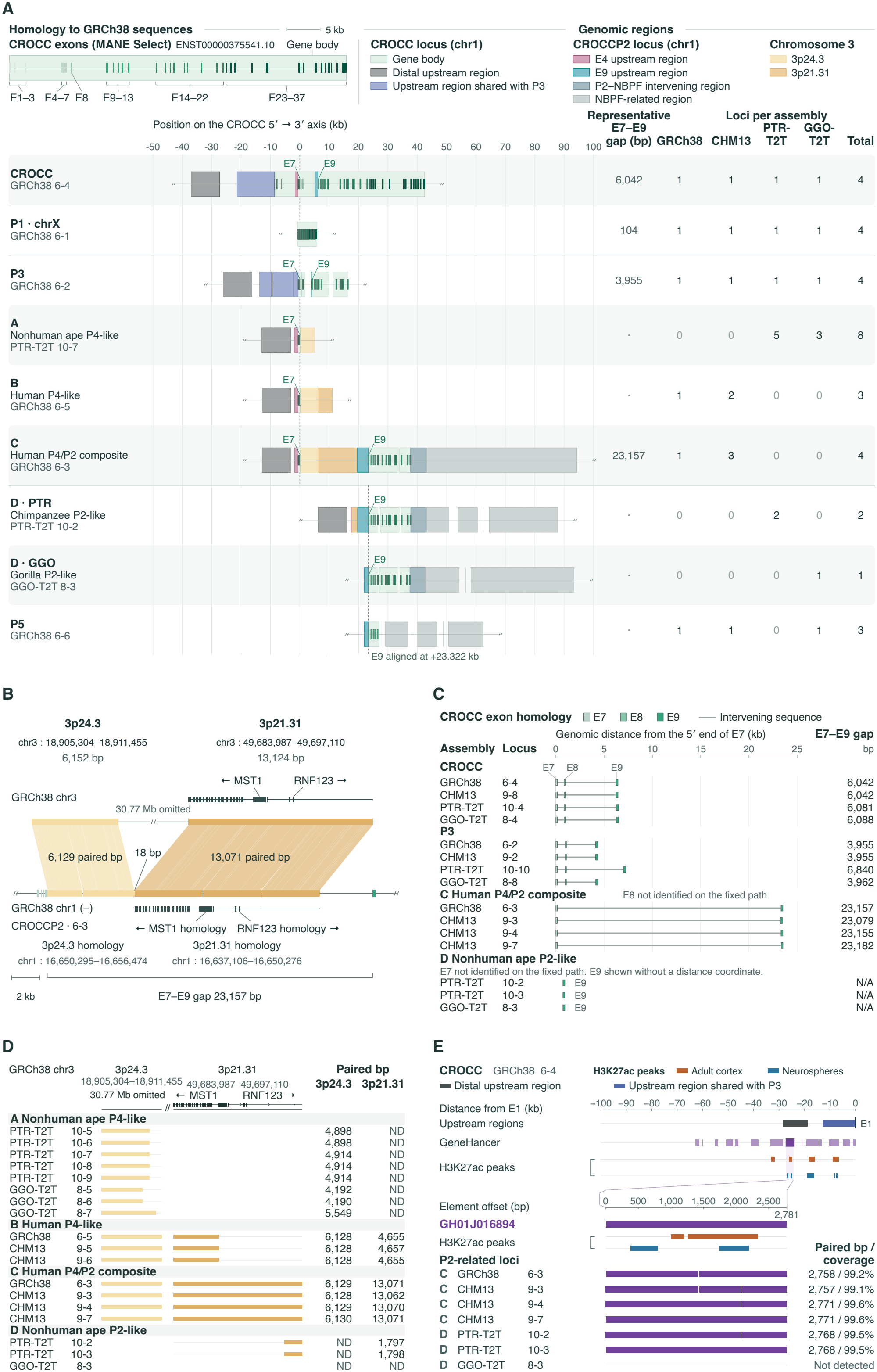
Genomic organization of CROCCP2 and CROCCP4 loci and retention of a candidate CROCC regulatory sequence. Locus and exon labels follow Figure 1. Groups A and B comprise standalone P4 loci in chimpanzee and gorilla and in humans, respectively. Group C comprises human composite P4–P2 loci and Group D comprises chimpanzee and gorilla P2 loci. “Paired bp” denotes the number of aligned nucleotide pairs, including mismatches but excluding gaps. **A.** Nine representative loci oriented 5′ to 3′ and colored by homology to the GRCh38 regions shown above. Loci are aligned at E7 (0 kb) or, for Group D and P5, at E9 (+23.322 kb). Double slashes mark the limits of the displayed intervals. E7–E9 gaps refer to representative loci, whereas counts include all loci in each group. A dot indicates that one endpoint was not detected. **B.** Ribbons connect two regions of chromosome 3 to the GRCh38 CROCCP2 locus on chromosome 1 (6-3), where the aligned segments lie 18 bp apart. Boxes and lines represent MST1 and RNF123 exons and introns, respectively, and their counterparts at 6-3. **C.** E7–E9 intervals aligned at the 5′ end of E7. The gap excludes E7 and E9 but includes E8 when present. In Group D, E7 was not recovered, so the gap is undefined (N/A) and E9 is shown without a distance coordinate. **D.** Bars indicate the portions of the chromosome 3 reference intervals in B that align to each of the 18 P2 and standalone P4 loci. ND indicates that no match could be assigned to the locus and does not necessarily imply a deletion. **E.** Top, GeneHancer regions predicted to target CROCC and H3K27ac peaks within 100 kb upstream of parental CROCC in GRCh38. Peaks were obtained from adult frontal cortex and neurospheres derived from the fetal ganglionic eminence. Bottom, coverage of GH01J016894 at the seven P2 loci, expressed as the percentage of the 2,781-bp reference sequence aligned. “Not detected” indicates no assignable match within 100 kb upstream of E4 in humans or E9 in chimpanzee and gorilla.

We measured the distance from E7, the last parental exon represented in the P4-like region, to E9, the first in the P2 region. At parental CROCC and CROCCP3, the interval between E7 and E9 included E8 and spanned 6,042–6,088 bp and 3,955–6,840 bp, respectively. At human CROCCP2 loci, the interval spanned 23,079–23,182 bp despite the absence of a detectable sequence homologous to E8 (Figure 2C).

#### In GRCh38, 82.9% of the E7–E9 interval at CROCCP2 aligns to two regions of chromosome 3

We first examined the 23,157-bp interval between E7 and E9 at the GRCh38 CROCCP2 locus (6-3). Of this sequence, 19,200 bp (82.9%) aligned to two regions of chromosome 3, 3p21.31 and 3p24.3 (Figure 2B and C).

Because MST1P2 was annotated between E7 and E9, we compared the intervening sequence with the MST1 locus at 3p21.31. In total, 13,071 bp aligned to a region extending from MST1 into the neighboring gene RNF123. The alignment covered all or part of each of the 18 exons and 17 introns of MST1. It continued across the intergenic region and through the first three exons and intervening introns of RNF123, ending within intron 3 (Figure 2B).

Annotations of segmental duplications between chromosomes 1 and 3 pointed to 3p24.3, which accounted for a further 6,129 bp. The two reference intervals lie approximately 30.77 Mb apart on chromosome 3. At CROCCP2 on chromosome 1, the corresponding segments were 18 bp apart (Figure 2B).

#### The two segments lie 18 bp apart at both P2 and standalone P4 loci in humans

In GRCh38, the segment matching 3p24.3 lay within the sequence that P2 and standalone P4 shared downstream of E7. We therefore asked whether the two segments also occurred together at standalone P4 loci and at the other human P2 loci. We found the same arrangement at all seven P2 and standalone P4 loci across the two human assemblies (two in GRCh38 and five in T2T-CHM13). In the 5′-to-3′ direction, the segment matching 3p24.3 preceded the segment matching 3p21.31, with 18 bp between them (Figure 2D and Supplementary Table S3).

Across these seven loci, 6,128–6,130 bp aligned to 3p24.3. At 3p21.31, the alignments shared a common starting position but differed in how far they extended. They were confined to the MST1 side of the reference interval at standalone P4 loci (4,655–4,657 bp) and extended into RNF123 at P2 loci (13,062–13,071 bp) (Figure 2D).

We found no such pair at any of the 11 P2 and standalone P4 loci across the chimpanzee and gorilla assemblies. At all eight standalone P4 loci, the sequence downstream of E7 matched only 3p24.3 (4,190–5,549 bp). Both chimpanzee P2 loci matched only the RNF123 side of 3p21.31 (1,797–1,798 bp). These alignments did not overlap the region on the MST1 side that matched human standalone P4 loci. At the gorilla P2 locus (8-3), no sequence matching either region met our criteria for assignment to the locus (Figure 2D and Supplementary Table S3).

The arrangement shared by human P2 and standalone P4 loci thus extended beyond E4–E7 to include the segment homologous to 3p24.3 and the MST1 portion of the second segment. At human P2 loci, the second segment extended into RNF123 and was followed by sequences homologous to E9–E22 of CROCC (Figure 2A and D).

#### Human and chimpanzee CROCCP2 loci retain more than 99% of a candidate regulatory sequence upstream of CROCC

We next examined the 5′ flank of the E4–E7 region shared by human P2 and standalone P4 loci. The sequence upstream of E4 was homologous to the more distal of the two regions upstream of parental CROCC shown in Figure 2A. At both chimpanzee P2 loci, a match to the same distal region lay upstream of E9, although we detected no E4–E7 segment. At the gorilla P2 locus, we detected neither segment (Figure 2A and Figure S3). Human and chimpanzee P2 loci thus retained sequences homologous to the region upstream of E1 despite lacking a detectable counterpart of E1 itself.

We therefore asked whether the distal region contained any candidate regulatory elements for CROCC. Of the GeneHancer regions overlapping the 100 kb immediately upstream of E1 in GRCh38, 17 had CROCC among their predicted targets. One of these, GH01J016894 (2,781 bp), lay entirely within the distal region. At the parental CROCC locus, GH01J016894 overlapped H3K27ac peaks in both adult frontal cortex and neurospheres derived from the ganglionic eminence of a 15-week human fetus (Figure 2E).

We assessed retention of GH01J016894 at all seven P2 loci across the four assemblies. At each locus, we searched the 100 kb immediately upstream of the first retained parental exon sequence (E4 in humans and E9 in chimpanzee and gorilla). Alignments covered 99.1–99.6% of GH01J016894 at the four P2 loci across the two human assemblies and 99.5% at each of the two chimpanzee P2 loci. At the gorilla P2 locus (8-3), no match within the 100-kb window met our criteria for assignment to the locus (Figure 2E).

Together, these results show that human CROCCP2 and standalone CROCCP4 loci share a composite genomic structure in which two segments homologous to chromosome 3 lie 18 bp apart downstream of the E4–E7 region. This arrangement was detected only in the two human assemblies. In contrast, nearly the entire upstream candidate regulatory sequence was retained at CROCCP2 loci in both humans and chimpanzees (Figure 2A, D and E).

### Part 3. Predicted coding sequences vary among species and among copies of CROCC paralogs

#### Predicted ORF lengths and reading frames differ among CROCC paralogs

Downstream of the shared candidate regulatory sequence, human and chimpanzee CROCCP2 loci differed in which parental exons they retained (Figure 2A and E). We asked whether differences in exon content across the CROCC family were reflected in the length and sequence of predicted open reading frames (ORFs).

We reconstructed candidate transcripts for all 33 loci across the four assemblies using the reference transcript for each locus type to model exon boundaries. At composite P4–P2 loci, we modeled the two components separately when we could not establish that they belonged to a single transcript. For each paralog, we compared ORFs starting at the ATG corresponding to the start codon of the GRCh38 reference ORF (Supplementary Table S1). We then determined which codons aligned in frame with the parental CROCC coding sequence (CDS) (Figure 3A).

**Figure 3.**
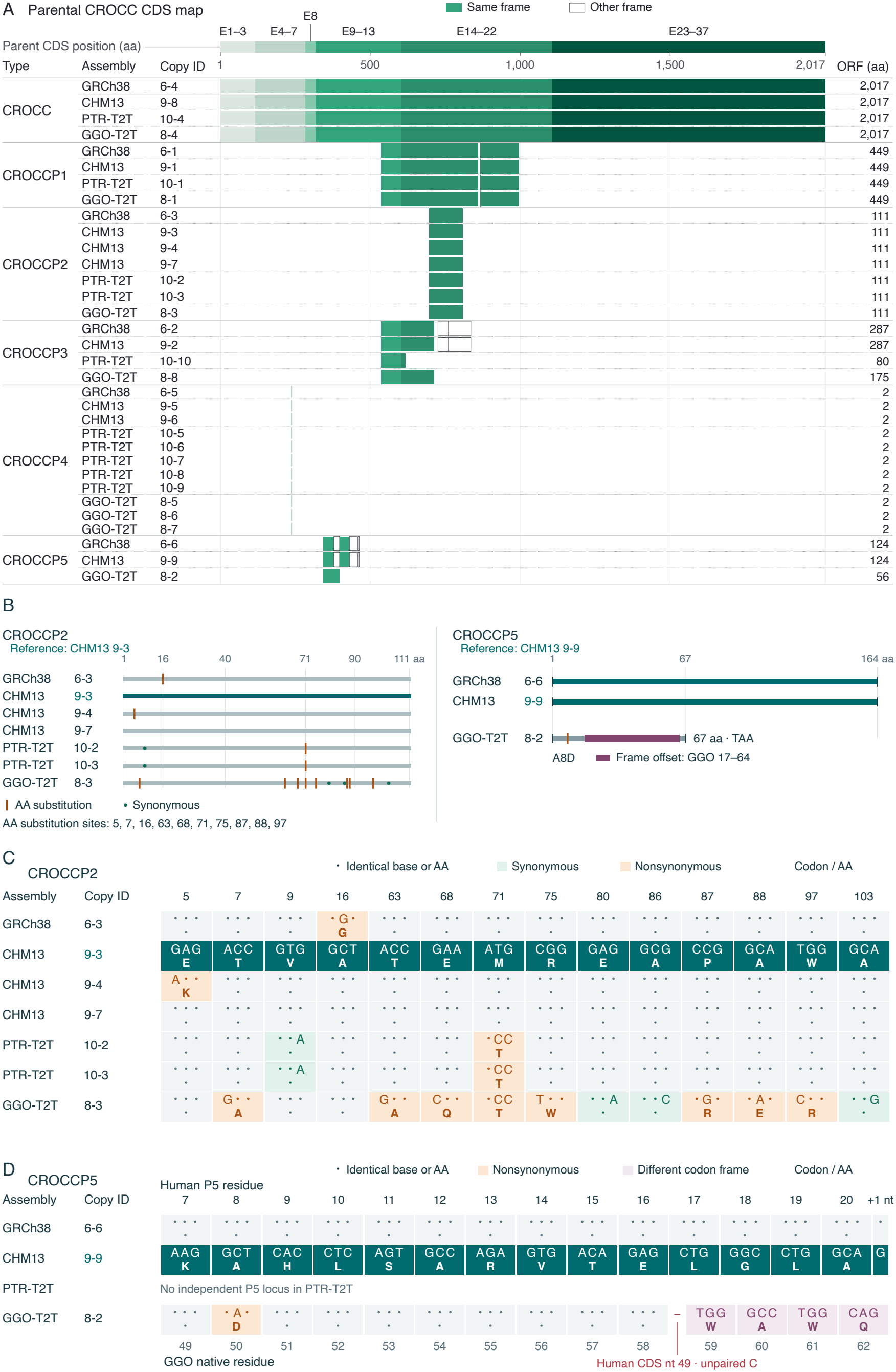
Predicted open reading frames in the CROCC gene family and sequence variation in CROCCP2 and CROCCP5. Assembly labels and Copy IDs follow Figure 1. Predicted open reading frames (ORFs) do not establish protein production at individual loci. **A.** ORFs at 33 loci mapped to residue positions in GRCh38 rootletin. Green segments align in frame with the parental CROCC coding sequence (CDS), with shades indicating exon groups. Open boxes indicate other reading frames. Ambiguously mapped codons are omitted, so gaps need not indicate deletions. ORF lengths are measured from the ATG corresponding to the GRCh38 reference start codon for each locus type. For gorilla CROCCP3 (8-8), 175 aa is a lower bound because no in-frame stop codon was detected. **B.** Sequence differences relative to CHM13 copies 9-3 (CROCCP2, left) and 9-9 (CROCCP5, right). Orange ticks mark amino acid differences and green dots mark synonymous substitutions. Panels A–C assume a GT–GG junction between reference exons 11 and 12 for gorilla CROCCP2. For CROCCP5, panels B and D use an alternative model with four GT–AG junctions and a different start codon from that in A. Purple marks the interval over which the gorilla frame offset could be traced continuously (residues 17–64). **C.** The 14 variable codons across seven 111-aa CROCCP2 ORFs. Codons appear above predicted amino acids. Dots indicate identity to 9-3. Light green and light orange indicate synonymous and nonsynonymous differences, respectively. **D.** Human CROCCP5 codons 7–20 and the following nucleotide aligned to the gorilla sequence. Symbols follow C, with 9-9 as the reference. The red gap aligns with human nucleotide 49 (C). Light purple marks shifted codon boundaries. The lower scale uses a 109-aa ORF that starts upstream on the same predicted gorilla transcript and shares the stop codon of the 67-aa ORF in B. Gorilla residue 59 in D therefore corresponds to residue 17 in B (Supplementary Table S1B).

The parental CROCC ORF was 2,017 amino acids (aa) long in all four assemblies. Each CROCCP1 locus yielded a 449-aa ORF, with 448 of 449 codons aligned in frame with the parental CDS. At all 11 standalone CROCCP4 loci across the four assemblies, by contrast, a stop codon immediately followed the second codon. At CROCCP3, predicted ORF length differed between humans (287 aa in both assemblies) and chimpanzee (80 aa). At the gorilla locus (8-8), the reconstructed sequence contained no in-frame stop codon, giving a lower bound of 175 aa (Figure 3A).

The predicted ORFs of CROCCP2 and CROCCP5 differed in how they aligned to the parental CDS. All 111 codons of the CROCCP2 reference ORF aligned in frame with the region encoding rootletin residues 698–808. In both human assemblies, the CROCCP5 ORF contained segments in and out of frame with the parental CDS (Figure 3A). We next examined whether the 111-aa ORF was retained across structurally distinct CROCCP2 loci and whether CROCCP5 loci with the same set of parental exons shared the same reading frame.

#### The 111-aa CROCCP2 ORF varies in sequence among species and among human copies

The CROCCP2 reference ORF corresponds to the 111-aa protein reported in humans^13^. We identified a candidate ORF of this length at all four CROCCP2 loci across the two human assemblies (one in GRCh38 and three in T2T-CHM13). Both chimpanzee loci also yielded a 111-aa ORF despite lacking the E4–E7 segment present at the human loci (Figure 2A and Figure 3A).

At the gorilla locus (8-3), two alternative splice acceptors yielded different ORF lengths. At the boundary corresponding to exons 11 and 12 of the CROCCP2 reference transcript, sequence similarity in the flanking regions and across the splice junction favored the noncanonical GT–GG model. We used this model, which yielded a 111-aa ORF, for the primary comparison (Figure 3A–C). A GT–AG junction with an acceptor 6 nt downstream yielded a 109-aa ORF (Supplementary Methods).

We compared the 333 nucleotides of each 111-aa ORF, excluding the stop codon, across all seven loci in the four assemblies. Of the 111 codons, 14 varied in nucleotide sequence. Ten of these codons varied in the amino acid they encoded, and four showed only synonymous substitutions (Figure 3B and C). At position 71, the predicted residue was methionine (ATG) at all four human loci and threonine (ACC) at both chimpanzee loci and the gorilla locus (Figure 3C).

The two chimpanzee copies were identical across all 333 nucleotides. In contrast, the four CROCCP2 loci across the two human assemblies yielded three distinct predicted amino acid sequences. Residue 16 distinguished the GRCh38 copy (glycine) from all three T2T-CHM13 copies (alanine). Within T2T-CHM13, the two copies at loci 9-3 and 9-7 were identical across all 333 nucleotides. Both had glutamate at position 5, whereas the copy at locus 9-4 had lysine (Figure 3B and C).

#### The predicted CROCCP5 ORF is shorter in gorilla than in humans under both transcript models

At CROCCP5, the same parental exons (E9–E13) were represented at all three loci, one in each human assembly and one in the gorilla assembly (Figure 1A and C). Using the exon boundaries and start codon of the GRCh38 reference model, we predicted a 124-aa ORF at each human locus and a 56-aa ORF at the gorilla locus (Figure 3A).

The GRCh38 reference transcript contains several noncanonical splice sites. To test whether the difference in ORF length persisted under a different transcript model, we modeled all four introns with canonical GT–AG splice junctions. We also changed the start site to the ATG corresponding to the start of the longest complete ORF in the alternative GRCh38 model. The predicted ORF remained shorter in gorilla (67 aa) than in either human assembly (164 aa) (Figure 3B, right, and Supplementary Table S1B).

In the alternative model, the human and gorilla reading frames diverged at codon 17 in the predicted second exon. The first nucleotide of this codon in the human 164-aa ORF (C at position 49) aligned to a gap in the gorilla genomic sequence. This single-nucleotide difference shifted the reading frame, and a stop codon (TAA) immediately followed codon 67 in gorilla (Figure 3B, right, and Figure 3D).

Despite differences in exon content, all seven CROCCP2 loci across the four assemblies yielded a 111-aa ORF when the GT–GG junction was used for gorilla. The predicted amino acid sequences varied among species and among human copies. At CROCCP5, both transcript models predicted a shorter ORF in gorilla than in humans despite retention of the same parental exons.

## Discussion

Our comparison of the CROCC gene family in humans, chimpanzees, and gorillas revealed variation in genomic structure and predicted coding sequences even among copies of the same paralog. CROCCP2 loci were present in all three species, whereas the composite genomic structure shared with standalone CROCCP4 loci was detected only in the two human assemblies (Figures 1 and 2). In contrast, human and chimpanzee CROCCP2 loci retained nearly the entire sequence of a candidate regulatory element upstream of parental CROCC (Figure 2E). Predicted coding sequences also varied among copies. At CROCCP2, predicted amino acid sequences differed among species and among human copies, while at CROCCP5, predicted ORF length differed between humans and gorillas despite retention of the same set of parental exons (Figure 3).

### Origins and structural diversification of the CROCC gene family

The presence or absence of parental intron sequences suggests that CROCC duplicates on the X chromosome and chromosome 1 arose through different mechanisms. Yang et al.^8^ described a putative intronless rootletin pseudogene on the human X chromosome. In all four assemblies, the single X-linked CROCCP1 locus contained sequences corresponding to all 37 parental exons within approximately 6.6 kb, with no detectable parental intron sequences (Figure 1C and Figure S2). This shared structure is consistent with retroposition of a spliced CROCC transcript in a common ancestor of the three species. In contrast, the duplicated loci on chromosome 1 (P2–P5) retained portions of parental introns along with a subset of parental exons, consistent with partial duplication of genomic DNA (Figure 1C, Figure 2A and Figure S3).

Among the five CROCC paralogs, copy numbers greater than one were confined to CROCCP2 and CROCCP4 in the assemblies examined. CROCCP1 and CROCCP3 were each present as a single copy in all four assemblies. In contrast, T2T-CHM13 contained three CROCCP2 loci and the chimpanzee assembly contained two. We identified two standalone CROCCP4 loci in T2T-CHM13, five in the chimpanzee assembly, and three in the gorilla assembly (Figure 1A). Both paralogs therefore occur in multiple copies outside humans, although these counts alone cannot establish when or in which lineages the duplications arose. Soto et al.^11^ classified CROCCP2 as expanded in humans and polymorphic in copy number within human populations. Ren et al.^12^ reported zero to seven CROCCP2 copies per haplotype in the human pangenome. This variation across hominid genomes and, for CROCCP2, within humans suggests that changes in the copy number of existing paralogs contributed to the diversification of the CROCC family.

### Evolution of the composite genomic structure shared by human CROCCP2 and CROCCP4 loci

Human CROCCP2 loci combine features of standalone CROCCP4 loci with those of CROCCP2 loci in chimpanzee and gorilla. The E4–E7 region and the downstream segment homologous to 3p24.3 are shared with standalone CROCCP4 loci, whereas the E9–E22 region is common to CROCCP2 loci in all three species (Figure 1C, Figure 2A and D). In GRCh38, most of the DNA between E7 and E9 at CROCCP2 aligns to two distant regions of chromosome 3 (Figure 2B and C). This combination is difficult to explain by duplication of a single contiguous segment of parental CROCC. In the human genome, duplicated segments from different loci can form larger blocks that undergo further duplication^17^. In the NOTCH2NL family^4^ and at HYDIN2^18^, partial gene duplicates have acquired new structures through association with sequences from other loci. The structure of human CROCCP2 likewise suggests that its formation involved rearrangements of sequences from multiple genomic regions.

The two segments homologous to chromosome 3 may have been duplicated together after they became juxtaposed. Their counterparts at 3p24.3 and 3p21.31 lie approximately 30.77 Mb apart. By contrast, at all seven P2 and standalone P4 loci across the two human assemblies, the segments occurred in the same order and were separated by 18 bp (Figure 2B and D, Supplementary Table S3). Welch et al.^19^ mapped a boundary of homology between chromosomes 1 and 3 and proposed that interchromosomal transposition, partial duplication, and amplification gave rise to repeated sequences on chromosome 1. Degen et al.^20^ showed that homology between the D1F15S1A locus on chromosome 1 and MST1 extended into exon 18 of MST1. Dennis et al.^21^ subsequently documented differences in the extent of duplication and copy number of the MST1L region between humans and other hominids. Our comparison places MST1-related sequences within a larger block shared by human P2 and standalone P4 loci that also includes the adjacent segment homologous to 3p24.3.

The extent of homology to 3p21.31 distinguishes human P2 from standalone P4 loci. On the 3p21.31 reference interval, the alignments for both types of human loci began at the same position on the MST1 side. Only the P2 alignments extended into RNF123, ending at the same position as the alignments for both chimpanzee P2 loci (Figure 2D and Supplementary Table S3). Thus, the interval represented at human P2 loci spans two nonoverlapping regions, one represented at human standalone P4 loci and the other at chimpanzee P2 loci. The difference between the two human structures could reflect either loss of part of a longer ancestral segment or addition of sequence to a shorter one. Our comparison does not establish which structure arose first.

### Retention of a candidate regulatory sequence and its implications for CROCCP2 expression

The composite structure and the upstream candidate regulatory sequence at CROCCP2 differed in their distribution across species. Both chimpanzee P2 loci retained nearly the entire sequence of GH01J016894, a candidate regulatory element upstream of parental CROCC, despite lacking the arrangement of chromosome 3 segments found at human P2 loci. Alignments upstream of E4 in humans and E9 in chimpanzee covered more than 99% of GH01J016894 at all six loci. At the gorilla P2 locus, we detected no assignable match within the 100 kb upstream of E9 (Figure 2A and E, Figure S3). Human and chimpanzee P2 loci thus retained a distal upstream sequence of parental CROCC even in the absence of detectable homology to its first exon.

The presence or absence of sequences homologous to GH01J016894 alone is therefore unlikely to explain the reported difference in CROCCP2 expression. In a reanalysis of single-cell transcriptomes, Van Heurck et al.^13^ detected CROCCP2 expression in human fetal cortex and found no detectable expression in chimpanzee cortical organoids. Because the samples differed in origin, the contribution of species differences remains uncertain. At NOTCH2NL loci, Real et al.^22^ found that chromatin accessibility differed among paralogs at some sites with nearly identical sequences. At CROCCP2 loci, differences in nucleotide sequence, flanking DNA, or chromatin accessibility could likewise affect regulatory activity. The H3K27ac peaks overlapping GH01J016894 in our analysis were mapped at parental CROCC (Figure 2E). Establishing whether the homologous sequences regulate CROCCP2 expression will require locus-specific evidence in comparable cell types and developmental stages.

### Assessing human specificity in predicted coding sequences

Even when a duplicated gene retains an ORF of the same length across species, its predicted amino acid sequence can reveal features characteristic of the human lineage. In our primary comparison, which assumed a noncanonical GT–GG splice junction in gorilla, we predicted a 111-aa ORF at all seven CROCCP2 loci across the four assemblies (Figure 3A and Supplementary Methods). At position 71, the predicted amino acid was methionine in all four human copies and threonine in both chimpanzee copies and the gorilla copy (Figure 3C). The human lineage may thus have retained the capacity to encode a 111-aa protein while diverging from the other two lineages at residue 71. Van Heurck et al.^13^ implicated the 111-aa human CROCCP2 protein in the regulation of neural progenitor proliferation during cortical development. Whether the difference at residue 71 affects this function remains unknown. Understanding how the role of CROCCP2 in cortical development evolved will therefore require examining both the regulation of CROCCP2 expression and the functional effects of amino acid differences.

The human CROCCP2 copies shared a residue that distinguished them from the other hominid copies examined, yet varied elsewhere in their predicted amino acid sequences. All three sequence variants predicted from the four human copies contained methionine at position 71. Residue 16 differed between the GRCh38 copy and all three T2T-CHM13 copies, whereas residue 5 varied within T2T-CHM13 (Figure 3B and C). A comparison based on a single human copy cannot establish whether an observed difference from other species is shared across human copies or restricted to a subset. Our findings suggest that even haplotypes with the same copy number may differ in the combination of amino acid sequences their copies could encode. Characterizing variation in CROCCP2 coding potential across human populations therefore requires determining both the number of copies on each haplotype and the amino acid sequence predicted for each copy.

At CROCCP5, ORF length differed despite shared exon content. The human and gorilla copies retained sequences homologous to E9–E13 (Figure 1C), yet both transcript models predicted a shorter ORF in gorilla (Figure 3A and B). In the alternative model, a single-nucleotide difference shifted the reading frame from codon 17 onward, placing the stop codon earlier in the gorilla ORF (Figure 3B and D). Together, CROCCP5 and CROCCP2 illustrate how conservation at one level can coexist with divergence at another. Copies that retain the same parental exons can differ in ORF length, and ORFs of the same length can encode distinct amino acid sequences. Assessing human specificity in the coding potential of duplicated genes therefore requires comparisons at each of these levels, both across species and among copies within humans.

## Limitations

Our comparison of two human assemblies and one assembly each for chimpanzee and gorilla cannot establish how widely the observed genomic structures and sequence variants are shared within each species. Differences in copy number between GRCh38 and T2T-CHM13 may reflect both differences in assembly completeness and structural variation between genomes. Comparisons across studies also depend on the criteria used to define individual copies. For example, the correspondence between the four tandemly duplicated regions reported by Van Heurck et al.^13^ in panTro6 and the two CROCCP2 loci identified here in the chimpanzee T2T assembly remains unresolved (Figure 1A). Comparisons across human and nonhuman hominid pangenomes could help determine whether the composite structure observed at human CROCCP2 loci and the predicted methionine at position 71 are widespread in humans and restricted to the human lineage.

Our reliance on human reference sequences may have limited the detection of divergent homologs and alternative transcript structures in other species. Failure to detect a homologous sequence therefore does not necessarily indicate a genomic deletion. In addition, selecting reference ORFs on the basis of their correspondence to the parental CROCC reading frame may have excluded alternative ORFs that arose after duplication. The order and molecular mechanisms of the rearrangements that generated the composite structures at CROCCP2 and CROCCP4 also remain uncertain. Comparisons across a broader range of primates and detailed analyses of duplication boundaries could help resolve this evolutionary history.

The regulatory activity of candidate sequences and the protein products of individual copies remain to be established. We assessed overlap with H3K27ac peaks only at the parental CROCC locus. Whether the homologous sequences at duplicated loci regulate CROCCP2 expression remains unknown. The predicted ORF length depended on splice acceptor choice at gorilla CROCCP2 and on transcript structure and start codon selection at CROCCP5. Establishing the biological consequences of these genomic differences will require identifying transcripts and protein products from individual copies through long-read RNA sequencing and proteomic analyses, together with experimental tests of regulatory activity and protein function.

## Conclusion

Our comparison of the CROCC gene family revealed distinct patterns of diversification in the genomic structure and predicted coding potential of individual duplicates. CROCCP2 loci were present in humans, chimpanzees, and gorillas, whereas the composite genomic structure shared by CROCCP2 and CROCCP4 was detected only in the two human assemblies examined. Human and chimpanzee CROCCP2 loci retained nearly the entire sequence of a candidate regulatory element of parental CROCC, and our primary comparison yielded a predicted 111-aa ORF in all three species. The four human copies yielded three distinct predicted amino acid sequences, all with methionine at position 71, whereas both chimpanzee copies and the gorilla copy were predicted to encode threonine at this position. The CROCC gene family thus illustrates how features characteristic of the human lineage may emerge through structural and sequence diversification even as other features of the same duplicated gene remain conserved across species.

## Materials and Methods

### Genome assemblies and annotations

We analyzed four genome assemblies. For humans (*Homo sapiens*), we used GRCh38.p14 (GCA_000001405.29)^23^ and T2T-CHM13v2.0 (GCA_009914755.4)^14^. For chimpanzee (*Pan troglodytes*) and gorilla (*Gorilla gorilla*), we used NHGRI_mPanTro3-v2.1_pri (GCF_028858775.2) and NHGRI_mGorGor1-v2.1_pri (GCF_029281585.2), respectively^16^.

We used transcript sequences (cDNA and ncRNA) and gene annotations (GTF) from Ensembl release 113 for GRCh38^24^ to define the human reference transcripts and their exon structures. We used GENCODE release 49^25^ for comparisons with annotated gene structures on GRCh38.

To identify repetitive sequences, we obtained RepeatMasker annotations for each assembly from the UCSC Genome Browser^26^. We converted the annotations to BED format and standardized chromosome names to match those in the corresponding genome sequence files.

### Identification of CROCC-related genomic loci

To identify CROCC-related loci, we searched all four genomes using the human cDNA collection from Ensembl release 113, including transcripts of CROCC and its paralogs, as queries. We ran BLASTN (BLAST+ 2.9.0)^27,28^ against the RefSeq genome sequences^29^ with DUST filtering and soft masking disabled. The RefSeq accessions for GRCh38.p14 and T2T-CHM13v2.0 were GCF_000001405.40 and GCF_009914755.1, respectively.

For each query transcript, we inferred the coordinates of individual exons on the cDNA from its alignment to the locus of origin in GRCh38. We compared these coordinates with the query coordinates of each high-scoring segment pair (HSP) in each assembly to determine which exons it represented. To delineate candidate loci, we chained HSPs on the same strand of the same chromosome, taking exon order and genomic distance into account.

We merged candidates from different transcripts that mapped to the same genomic locus. When similar sequences homologous to the same exons recurred in close proximity, we distinguished individual copies by examining whether multiple query transcripts supported a separate combination of exons in each region.

We grouped candidate loci into gene families based on the combination and order of sequences homologous to exons of a common parental gene. We included loci at which sequences homologous to multiple parental exons were contiguous, with no intervening introns.

We selected the family containing parental CROCC and counted each distinct genomic locus as one copy. We assigned a unique identifier (Copy ID) to each of the 33 loci. Supplementary Table S2 lists the genomic coordinates, strand, and classification of each locus.

### Exon homology analysis and paralog classification

To classify the 33 loci, we used the MANE Select transcript of CROCC (ENST00000375541.10)^30^ and the Ensembl Canonical transcripts of CROCCP1–CROCCP5 from Ensembl release 113 as references. We also checked the exon assignments at the parental CROCC locus in T2T-CHM13 against the human RefSeq transcript NM_014675.5.

We searched the genomic sequences of all 33 loci using BLASTN (BLAST+ 2.17.0), with each full-length reference transcript and its individual exons as separate queries. We also included a transcript annotated as a long noncoding RNA (lncRNA) at the CROCCP3 locus (Supplementary Table S1).

We split HSPs from full-length transcript queries at the exon boundaries of the reference transcript and evaluated the resulting segments together with HSPs from individual exon queries. We defined the number of aligned nucleotide pairs (*N*_paired_) as the number of alignment columns containing a nucleotide in both sequences. This count included mismatches and excluded columns containing a gap.

We retained candidate intervals with at least 35 aligned nucleotide pairs, at least 70% nucleotide identity, and an E-value ≤ 0.001 for the original HSP. We calculated percent identity using all alignment columns, including those with gaps, as the denominator. Among chains consistent with the strand of the locus and the order of the intervals in both sequences, we selected the chain with the largest total number of matching nucleotides after accounting for overlaps (Supplementary Methods).

We assigned each locus to one of six types, parental CROCC (Parent) or CROCCP1–CROCCP5 (P1–P5), based on the combination, order, and relative genomic positions of sequences homologous to reference exons. We distinguished Parent and P1 loci by the arrangement of sequences homologous to parental exons. These sequences were separated by introns at Parent loci and contiguous at P1 loci. For P5, we examined whether sequences homologous to the five exons of CROCCP5 formed a distinct locus.

Because P2, P3, and P4 can all contain sequences homologous to exons 4–7 (E4–E7) of parental CROCC, we first delineated P2 and P3 loci using the CROCCP2 and CROCCP3 reference transcripts, respectively. We classified a region homologous to E4–E7 as P4 only if it matched the CROCCP4 reference transcript and formed a distinct locus outside the P2 and P3 loci.

We assessed retention of each of the 37 parental CROCC exons (6,660 nt in total). We scored an exon as retained if a selected alignment covered all or part of it and recorded it as “not recovered” if no alignment met the selection criteria. At each locus, we defined the exon homology span as the genomic interval bounded by the outermost positions aligned to parental exons. We used this span to compare chromosomal positions and orientations without refining exon boundaries on the basis of splice sites (Figure 1B and C).

### Comparative analysis of genomic structures

To compare introns and flanking genomic DNA across the 33 loci, we extended the exon homology span of each locus by up to 300 kb on either side. We aligned genomic sequences with minimap2 (v2.30-r1287, asm20 preset)^31^ and performed local sequence similarity searches with BLASTN (BLAST+ 2.16.0).

We defined nine reference intervals on GRCh38. At the parental CROCC locus (6-4), we used the 51,034-bp sequence from the 5′ end of E1 to the 3′ end of E37, including all 36 introns, and two upstream regions. At and around the CROCCP2 locus (6-3), we used the regions upstream of the sequences corresponding to parental E4 and E9, the sequence between CROCCP2 and the NBPF-related region, and the NBPF-related region itself. The remaining two intervals were on chromosome 3 at 3p24.3 and 3p21.31, as defined in the next section.

We selected sequences corresponding to each reference interval based on alignment length, percent nucleotide identity, and the number of aligned nucleotide pairs in regions that RepeatMasker did not annotate as repetitive. To distinguish neighboring copies, we used the corresponding parental exon numbers and the positions and orientations of surrounding homologous sequences. We flagged intervals that could not be assigned unambiguously to a single copy. The Supplementary Methods provide the reference coordinates and selection criteria for each component.

We oriented each locus in the direction of parental CROCC transcription and preserved genomic distances within each locus. We plotted alignments to the full genomic span of parental CROCC as a background track and overlaid the intervals homologous to parental exons and other genomic components. For each selected alignment, we displayed all aligned nucleotide pairs, including those in repetitive sequences (Figure 2A).

We divided the 18 P2 and P4 loci into four groups based on the combination of sequences homologous to exons and surrounding genomic DNA. We assigned standalone P4 loci in chimpanzee and gorilla to Group A and those in humans to Group B. Group C comprised human composite P4–P2 loci, and Group D comprised chimpanzee and gorilla P2 loci.

At each locus classified as parental CROCC, CROCCP1, CROCCP2, or CROCCP3, we measured the genomic distance between the 3′ end of the sequence corresponding to E7 and the 5′ end of the sequence corresponding to E9. We excluded both endpoint nucleotides and included the sequence corresponding to E8 when present. We did not calculate a distance if either E7 or E9 was not recovered (Figure 2A and C, Figure S3).

### Identification and comparative analysis of chromosome 3-related sequences

At human CROCCP2 loci, we defined the intervening region as the sequence between the segments homologous to E7 and E9 of parental CROCC. GENCODE release 49 annotates MST1P2 within this region at the GRCh38 CROCCP2 locus (6-3). We therefore used the 5,528-bp genomic sequence of MST1 on chromosome 3, including exons and introns, as a BLASTN (BLAST+ 2.17.0) query against the intervening regions at all four human CROCCP2 loci. To locate sequences homologous to RNF123, we compared the coordinates of each intervening region with those of hits from our earlier searches using transcript sequences.

To examine interchromosomal segmental duplications (SDs), we used the genomicSuperDups tracks for hg19 and GRCh38 in the UCSC Genome Browser^32^ and the SEDEF annotations for T2T-CHM13^15,33^. We extracted SDs linking the region around MST1L on chromosome 1 to chromosome 3 in hg19. By comparing these SDs with those annotated in GRCh38 and T2T-CHM13, we selected 3p24.3 and 3p21.31 for further analysis.

In GRCh38, we extended two intervals by 30 kb on either side, one at 3p24.3 defined by the SD annotations and the other at 3p21.31 encompassing MST1 and RNF123. We used the extended intervals as queries in minimap2 (asm20) alignments to locus 6-3 and its flanking sequences. In each primary alignment, we used the outermost nucleotides on chromosome 3 aligned to the CROCCP2 locus as the boundaries of the reference interval. The resulting intervals were chr3:18,905,304–18,911,455 (6,152 bp) at 3p24.3 and chr3:49,683,987–49,697,110 (13,124 bp) at 3p21.31.

For 3p21.31, we used the MANE Select transcripts of MST1 and RNF123 from Ensembl release 113 to delineate the exons and introns of both genes and the intergenic sequence between the two transcripts. We then determined which portions of each interval aligned to the CROCCP2 locus (6-3) (Figure 2B).

We used each reference interval as a query to compare the extent and arrangement of homologous sequences at the 18 P2 and P4 loci across the four assemblies. We assigned each segment to a locus by comparing the positions and orientations of alignments obtained with minimap2 and BLASTN (BLAST+ 2.16.0). We also considered the number of aligned nucleotide pairs in nonrepetitive sequence and the distance to each locus. To measure the length of each homologous segment, we counted each reference position aligned to a target nucleotide once in the selected primary minimap2 alignment. We excluded alternative alignments from this count (Figure 2D).

At the seven human loci with matches to both reference intervals, we determined the order of the two segments in the 5′-to-3′ direction of each locus. We measured the distance between the segments by counting the nucleotides strictly between their nearest aligned bases. The Supplementary Methods describe how we defined and selected candidate intervals. Supplementary Table S3 gives the reference and target coordinates of both ends of each selected alignment and the number of aligned nucleotide pairs for the 18 loci, along with the distance between segments for the seven loci with both matches.

### Analysis of putative regulatory sequences

Using the MANE Select transcript of parental CROCC on GRCh38, we defined a 100-kb window immediately upstream of the 5′ end of the first exon (chr1:16,821,931–16,921,930). From the GeneHancer track (v4.8) in the UCSC Genome Browser^34^, we selected candidate regulatory regions that overlapped this window and included CROCC among their predicted target genes.

We obtained H3K27ac ChIP-seq peak intervals from ENCODE for adult frontal cortex (area 46, ENCSR016XBE)^35^ and neurospheres derived from the ganglionic eminence of a 15-week human fetus (ENCSR379WXM)^36^. For each sample, we determined the extent of overlap between the peaks and each candidate region.

We focused on GH01J016894 (chr1:16,894,795–16,897,575, 2,781 bp), which lay entirely within the distal region upstream of parental CROCC and overlapped H3K27ac peaks in both samples. We compared retention of sequences homologous to GH01J016894 across the seven CROCCP2 loci.

At each CROCCP2 locus, we examined the 100 kb immediately upstream of the 5′ end of the first retained parental exon sequence, taking strand orientation into account. This sequence corresponded to E4 at the four human loci and to E9 at the three chimpanzee and gorilla loci.

We used the minimap2 alignments from the genomic structure analysis to identify sequences homologous to GH01J016894 in each upstream window. We assigned matches to loci based on their positions relative to surrounding homologous sequences and on alignments in nonrepetitive regions. Within the selected alignment block, we counted aligned nucleotide pairs even in repetitive sequences. We did not sum counts across blocks (Supplementary Methods).

We calculated the percentage of the reference sequence retained at each locus (*R*) using the following equation.

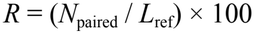

Here, *L*_ref_ is the full length of GH01J016894 (2,781 bp), and *N*_paired_ is the number of aligned nucleotide pairs between GH01J016894 and the upstream sequence of the locus within the selected block.

We assessed overlap with H3K27ac peaks only at the parental CROCC locus in GRCh38. At each CROCCP2 locus, we assessed retention of genomic sequence homologous to the candidate regulatory region (Figure 2E).

### Reconstruction of paralog-specific exon structures

We inferred exon structures at each locus using the reference transcripts selected for paralog classification (Supplementary Table S1). Of the two transcripts at the CROCCP3 locus, we chose ENST00000263511.8 as the primary reference because its full nucleotide sequence and all 14 exon–exon junctions matched those of the human RefSeq transcript NR_023386.1.

We used local BLASTN searches to identify the genomic region corresponding to each exon. For the long terminal exon of CROCCP3, we repeated the search after extending each CROCCP3 locus by 10 kb on either side. For GRCh38, we used the exon boundaries annotated in Ensembl release 113. For each of the other three assemblies, we locally aligned the GRCh38 genomic sequence spanning 100 bp on either side of each boundary to the corresponding region. We checked whether sequences on both sides of the boundary aligned and whether the boundary mapped uniquely to the same position under both linear and affine gap penalties.

We searched for alternative splice sites near the initial boundaries inferred from local BLASTN searches. We examined donor and acceptor motifs and compared each junction-spanning sequence (20 nt on each side) with the reference transcript. We also evaluated genomic alignments around the boundaries and checked the models against available RefSeq annotations (Supplementary Methods). For gorilla CROCCP2, both genomic and junction-spanning sequences provided stronger support for a GT–GG junction between exons 11 and 12. We used this junction for the main comparison and also evaluated a GT–AG junction with an acceptor 6 nt downstream.

Because the CROCCP5 reference transcript contains several noncanonical splice sites, we also analyzed an alternative five-exon model in which nearby splice sites yielded GT–AG junctions for all four introns. To infer exon positions, we used Ensembl release 113 annotations for GRCh38, sequences homologous to ENST00000436658.1 for T2T-CHM13, and the CAT/Liftoff v1.0 projected annotation for gorilla^16^.

We extracted genomic sequences at the exon coordinates of each model and concatenated them in transcriptional order to reconstruct candidate transcripts. Where exon boundaries or connections between exons remained uncertain, we treated each supported segment as a separate partial model. At composite loci, we likewise kept the CROCCP4-like and CROCCP2-like components separate when we could not establish that they belonged to a single transcript.

### ORF identification and comparative sequence analysis

We examined all three reading frames in the direction of transcription for each reconstructed sequence. We defined a complete open reading frame (ORF) as the sequence from an ATG to the first in-frame stop codon (TAA, TAG, or TGA). We excluded the stop codon from the predicted amino acid count. If the sequence ended before an in-frame stop codon was reached, we used the number of complete codons as a lower bound on ORF length.

Using alignments of the parental CROCC MANE Select transcript to the genomic sequence of each locus, we compared each ORF codon with the parental CROCC coding sequence (CDS). We scored a codon as in frame with the parental CDS if its three nucleotides aligned, in order, to the first, second, and third positions of a single parental codon. We excluded regions where the nucleotide correspondence was ambiguous.

For parental CROCC, we used the CDS of the GRCh38 MANE Select transcript as the reference. For each paralog, we identified all complete ORFs in the GRCh38 reference transcript and considered only those whose start codons aligned in frame with the parental CDS. We selected the ORF with the largest number of codons in that frame as the reference ORF (Supplementary Table S1). At each locus, we verified that the three nucleotides of the reference start codon aligned to a contiguous ATG. We then mapped the codons of the ORF beginning at that ATG to residue positions in the 2,017-aa parental CROCC protein (Figure 3A).

We generated separate codon alignments for CROCCP1 and CROCCP2 using MACSE (v2.07)^37^. For each of the other locus types, we aligned the predicted amino acid sequences with MAFFT (v7.526)^38^ and assigned the corresponding codon to each aligned residue. For CROCCP2, we compared the 333 nucleotides of the 111-aa ORF across all seven loci, excluding the stop codon. Using T2T-CHM13 locus 9-3 as the reference, we classified substitutions as nonsynonymous if they changed the predicted amino acid and synonymous if they did not (Figure 3B and C). We also included the 109-aa ORF predicted for gorilla under the alternative GT–AG splice model.

For the alternative CROCCP5 model, we used the ATG corresponding to the start codon of the longest complete ORF in the GRCh38 model (164 aa). We aligned the nucleotide sequences using T2T-CHM13 locus 9-9 as the reference. We translated each sequence independently and mapped codon positions onto the nucleotide alignment to compare reading frames and stop codon positions (Figure 3B and D).

For residue numbering in Figure 3D, we used a 109-aa ORF on the same predicted gorilla transcript. Its start codon lies upstream of the ATG used for the comparison. Residue 59 of this ORF corresponds to residue 17 of the 67-aa ORF shown in Figure 3B (right).

## Data availability

The genome sequences, transcript sequences, and annotations used in this study are available from NCBI, Ensembl, GENCODE, and the UCSC Genome Browser. The H3K27ac ChIP-seq peak data are available from the ENCODE portal. Accession numbers, release numbers, and track names are provided in the Materials and Methods and Supplementary Methods. Supplementary Table S1 lists the reference transcripts and reference ORFs. Supplementary Table S2 provides the genomic coordinates, strand, and classification of all 33 CROCC-related loci. For the 18 P2 and P4 loci, Supplementary Table S3 reports the coordinates and numbers of aligned nucleotide pairs for matches to the two reference intervals on chromosome 3, together with the distance between the two segments where both were detected.

## Code availability

Software versions and settings for BLAST+, minimap2, MACSE, and MAFFT are given in the Materials and Methods and Supplementary Methods. Inquiries about access to the scripts developed for sequence analysis and figure preparation should be directed to the corresponding authors.

## Author contributions

Y.N. performed all analyses, prepared the figures, and drafted the manuscript. Y.H. supervised the project, and I.K.S. supervised the study.

## Acknowledgments

We thank all lab members of the laboratory. Part of the computational analysis was performed using the NIG Supercomputer at the National Institute of Genetics. This work was supported by MEXT Supporting Pioneering Research through AI for 1,000 Discovery challenges Program (SPReAD) Japan Grant Number JPMXP1726274624 to Y.N. This research was supported by AMED (grants JP26gm2210004, JP25gm7010016, JP24tm0524007, and JP20gm6310006), JST FOREST (JPMJFR214T), and MEXT KAKENHI (JP22H02628, JP20H04860, JP25K02280, and JP26H01794) to I.K.S. We also gratefully acknowledge support from the Molecular Biology Society of Japan (MBSJ) via the Tomizawa Jun-ichi & Keiko Fund for Young Scientists, the Takeda Science Foundation, and the SECOM Science and Technology Foundation. This work was supported by Japan Agency for Medical Research and Development (AMED) grant JP24zf0127011.

## References

1. Dennis, M. Y. & Eichler, E. E. Human adaptation and evolution by segmental duplication. Curr. Opin. Genet. Dev. 41, 44–52 (2016).

2. Charrier, C. et al. Inhibition of SRGAP2 function by its human-specific paralogs induces neoteny during spine maturation. Cell 149, 923–935 (2012).

3. Florio, M. et al. Human-specific gene ARHGAP11B promotes basal progenitor amplification and neocortex expansion. Science 347, 1465–1470 (2015).

4. Fiddes, I. T. et al. Human-specific NOTCH2NL genes affect Notch signaling and cortical neurogenesis. Cell 173, 1356–1369.e22 (2018).

5. Suzuki, I. K. et al. Human-Specific NOTCH2NL Genes Expand Cortical Neurogenesis through Delta/Notch Regulation. Cell 173, 1370–1384.e16 (2018).

6. Dennis, M. Y. et al. Evolution of human-specific neural SRGAP2 genes by incomplete segmental duplication. Cell 149, 912–922 (2012).

7. Florio, M., Namba, T., Pääbo, S., Hiller, M. & Huttner, W. B. A single splice site mutation in human-specific ARHGAP11B causes basal progenitor amplification. Sci. Adv. 2, e1601941 (2016).

8. Yang, J. et al. Rootletin, a novel coiled-coil protein, is a structural component of the ciliary rootlet. J. Cell Biol. 159, 431–440 (2002).

9. Yang, J. et al. The ciliary rootlet maintains long-term stability of sensory cilia. Mol. Cell. Biol. 25, 4129–4137 (2005).

10. Bahe, S., Stierhof, Y.-D., Wilkinson, C. J., Leiss, F. & Nigg, E. A. Rootletin forms centriole-associated filaments and functions in centrosome cohesion. J. Cell Biol. 171, 27–33 (2005).

11. Soto, D. C. et al. Human-specific gene expansions contribute to brain evolution. Cell 188, 5363–5383.e22 (2025).

12. Ren, L. et al. Pangenome discovery and characterization of human protein-coding duplicated genes. bioRxiv 2026.08.05.743125 (2026).

13. Van Heurck, R. et al. CROCCP2 acts as a human-specific modifier of cilia dynamics and mTOR signaling to promote expansion of cortical progenitors. Neuron 111, 65–80.e6 (2023).

14. Nurk, S. et al. The complete sequence of a human genome. Science 376, 44–53 (2022).

15. Vollger, M. R. et al. Segmental duplications and their variation in a complete human genome. Science 376, eabj6965 (2022).

16. Yoo, D. et al. Complete sequencing of ape genomes. Nature 641, 401–418 (2025).

17. Jiang, Z. et al. Ancestral reconstruction of segmental duplications reveals punctuated cores of human genome evolution. Nat. Genet. 39, 1361–1368 (2007).

18. Dougherty, M. L. et al. The birth of a human-specific neural gene by incomplete duplication and gene fusion. Genome Biol. 18, 49 (2017).

19. Welch, H. M., Darby, J. K., Pilz, A. J., Ko, C. M. & Carritt, B. Transposition, amplification, and divergence in the origin of the DNF15 loci, a polymorphic repetitive sequence family on chromosomes 1 and 3. Genomics 5, 423–430 (1989).

20. Degen, S. J. et al. Structure of the human D1F15S1A locus: a chromosome 1 locus with 97% identity to the chromosome 3 gene coding for hepatocyte growth factor-like protein. DNA Sequence 8, 409–413 (1998).

21. Dennis, M. Y. et al. The evolution and population diversity of human-specific segmental duplications. *Nat*. Ecol. Evol. 1, 0069 (2017).

22. Real, T. D. et al. Genetic diversity and regulatory features of human-specific NOTCH2NL duplications. Cell Genom. 6, 101194 (2026).

23. Schneider, V. A. et al. Evaluation of GRCh38 and de novo haploid genome assemblies demonstrates the enduring quality of the reference assembly. Genome Res 27, 849–864 (2017).

24. Dyer, S. C. et al. Ensembl 2025. Nucleic Acids Res. 53, D948–D957 (2025).

25. Mudge, J. M. et al. GENCODE 2025: reference gene annotation for human and mouse. Nucleic Acids Res. 53, D966–D975 (2025).

26. Casper, J. et al. The UCSC Genome Browser database: 2026 update. Nucleic Acids Res. 54, D1331–D1335 (2026).

27. Camacho, C. et al. BLAST+: architecture and applications. BMC Bioinformatics 10, 421 (2009).

28. Altschul, S. F., Gish, W., Miller, W., Myers, E. W. & Lipman, D. J. Basic local alignment search tool. J Mol Biol 215, 403–410 (1990).

29. Goldfarb, T. et al. NCBI RefSeq: reference sequence standards through 25 years of curation and annotation. Nucleic Acids Res. 53, D243–D257 (2025).

30. Morales, J. et al. A joint NCBI and EMBL-EBI transcript set for clinical genomics and research. Nature 604, 310–315 (2022).

31. Li, H. Minimap2: pairwise alignment for nucleotide sequences. Bioinformatics 34, 3094–3100 (2018).

32. Bailey, J. A. et al. Recent segmental duplications in the human genome. Science 297, 1003–1007 (2002).

33. Numanagic, I. et al. Fast characterization of segmental duplications in genome assemblies. Bioinformatics 34, i706–i714 (2018).

34. Fishilevich, S. et al. GeneHancer: genome-wide integration of enhancers and target genes in GeneCards. Database (Oxford) 2017, (2017).

35. Roadmap Epigenomics Consortium et al. Integrative analysis of 111 reference human epigenomes. Nature 518, 317–330 (2015).

36. Davis, C. A. et al. The Encyclopedia of DNA elements (ENCODE): data portal update. Nucleic Acids Res. 46, D794–D801 (2018).

37. Ranwez, V., Douzery, E. J. P., Cambon, C., Chantret, N. & Delsuc, F. MACSE v2: Toolkit for the alignment of Coding Sequences accounting for frameshifts and stop codons. Mol. Biol. Evol. 35, 2582–2584 (2018).

38. Katoh, K. & Standley, D. M. MAFFT multiple sequence alignment software version 7: improvements in performance and usability. Mol. Biol. Evol. 30, 772–780 (2013).

