## Supplementary Figures S1-S3 for "Genomic structure and evolutionary diversification of human CROCC gene family"

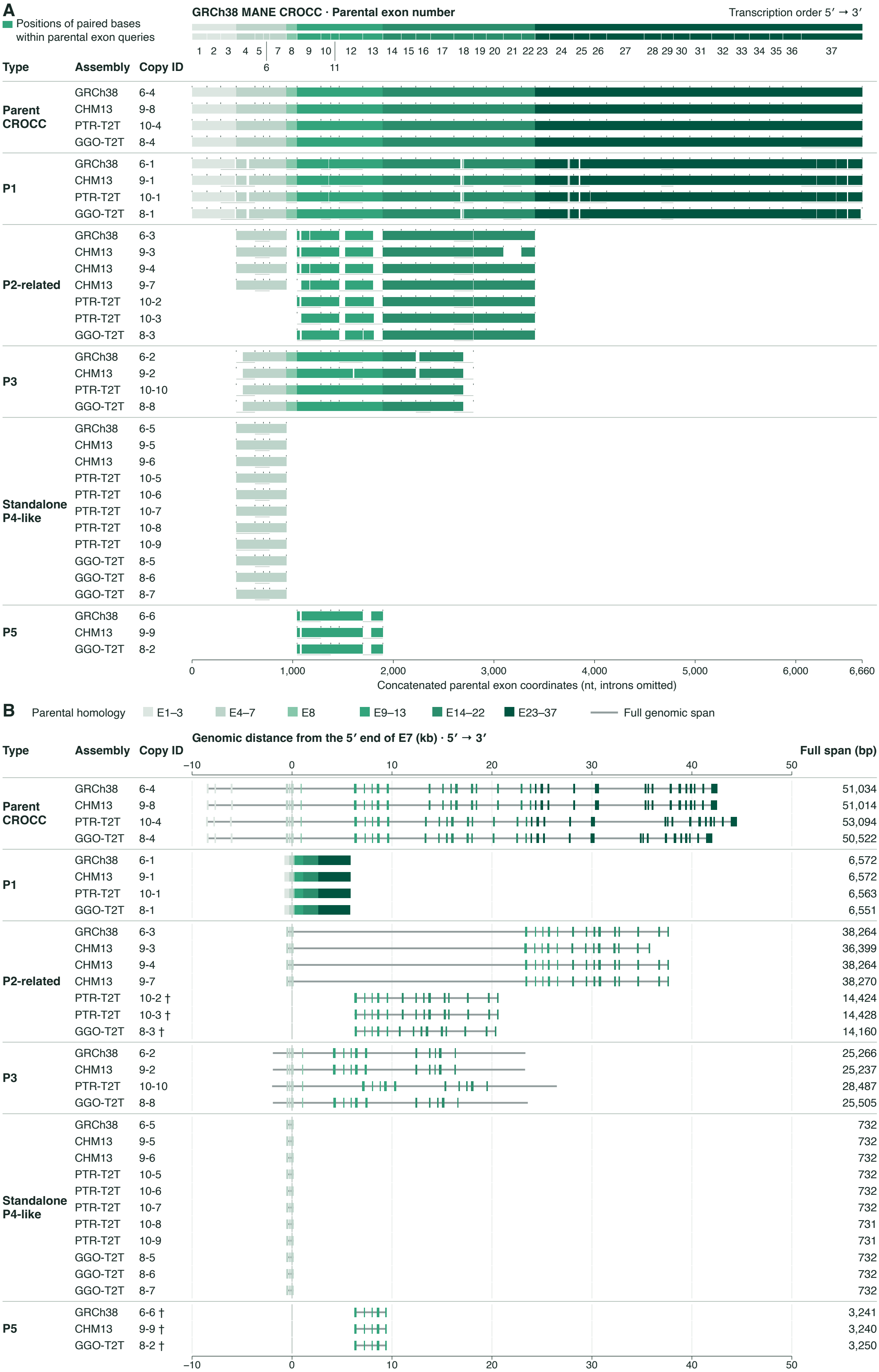

A
Positions of paired bases within parental exon queries
GRCh38 MANE CROCC · Parental exon number
Transcription order 5′ → 3′
1 2 3 4 5 6 7 8 9 10 11 12 13 14 15 16 17 18 19 20 21 22 23 24 25 26 27 28 29 30 31 32 33 34 35 36 37
Type Assembly Copy ID
Parent CROCC
GRCh38 6-4
CHM13 9-8
PTR-T2T 10-4
GGO-T2T 8-4
P1
GRCh38 6-1
CHM13 9-1
PTR-T2T 10-1
GGO-T2T 8-1
P2-related
GRCh38 6-3
CHM13 9-3
CHM13 9-4
CHM13 9-7
PTR-T2T 10-2
PTR-T2T 10-3
GGO-T2T 8-3
P3
GRCh38 6-2
CHM13 9-2
PTR-T2T 10-10
GGO-T2T 8-8
Standalone P4-like
GRCh38 6-5
CHM13 9-5
CHM13 9-6
PTR-T2T 10-5
PTR-T2T 10-6
PTR-T2T 10-7
PTR-T2T 10-8
PTR-T2T 10-9
GGO-T2T 8-5
GGO-T2T 8-6
GGO-T2T 8-7
P5
GRCh38 6-6
CHM13 9-9
GGO-T2T 8-2
0 1,000 2,000 3,000 4,000 5,000 6,000 6,660
Concatenated parental exon coordinates (nt, introns omitted)
B
Parental homology
E1–3
E4–7
E8
E9–13
E14–22
E23–37
Full genomic span
Genomic distance from the 5′ end of E7 (kb) · 5′ → 3′
Type Assembly Copy ID Full span (bp)
−10 0 10 20 30 40 50
Parent CROCC
GRCh38 6-4 51,034
CHM13 9-8 51,014
PTR-T2T 10-4 53,094
GGO-T2T 8-4 50,522
P1
GRCh38 6-1 6,572
CHM13 9-1 6,572
PTR-T2T 10-1 6,563
GGO-T2T 8-1 6,551
P2-related
GRCh38 6-3 38,264
CHM13 9-3 36,399
CHM13 9-4 38,264
CHM13 9-7 38,270
PTR-T2T 10-2 † 14,424
PTR-T2T 10-3 † 14,428
GGO-T2T 8-3 † 14,160
P3
GRCh38 6-2 25,266
CHM13 9-2 25,237
PTR-T2T 10-10 28,487
GGO-T2T 8-8 25,505
Standalone P4-like
GRCh38 6-5 732
CHM13 9-5 732
CHM13 9-6 732
PTR-T2T 10-5 732
PTR-T2T 10-6 732
PTR-T2T 10-7 732
PTR-T2T 10-8 731
PTR-T2T 10-9 731
GGO-T2T 8-5 732
GGO-T2T 8-6 732
GGO-T2T 8-7 732
P5
GRCh38 6-6 † 3,241
CHM13 9-9 † 3,240
GGO-T2T 8-2 † 3,250
−10 0 10 20 30 40 50

**Supplementary Figure S1. Retention and genomic arrangement of sequences homologous to parental CROCC exons at CROCC-related loci.**

**A.** Nucleotide coverage of the 37 exons of the GRCh38 CROCC MANE Select transcript across 33 loci. Exons are drawn to scale in transcriptional order, with introns omitted (6,660 nt total). Colored positions align to a nucleotide at the indicated locus. Uncolored positions lack a corresponding nucleotide in the selected alignments. **B.** Genomic positions of the same sequences on a common 5′-to-3′ scale. Loci are aligned at the 5′ end of E7. Where E7 was not recovered (†), the midpoint of E12 is aligned to its counterpart in parental GRCh38 CROCC. Colored blocks mark sequences homologous to parental exons. Gray lines show the full genomic span (bp, right), including exons of inferred transcripts, partial and alternative models, and regions with unresolved boundaries. This span can extend beyond the outermost positions aligned to parental exons, which define the span in Figure 1B and Supplementary Table S2.

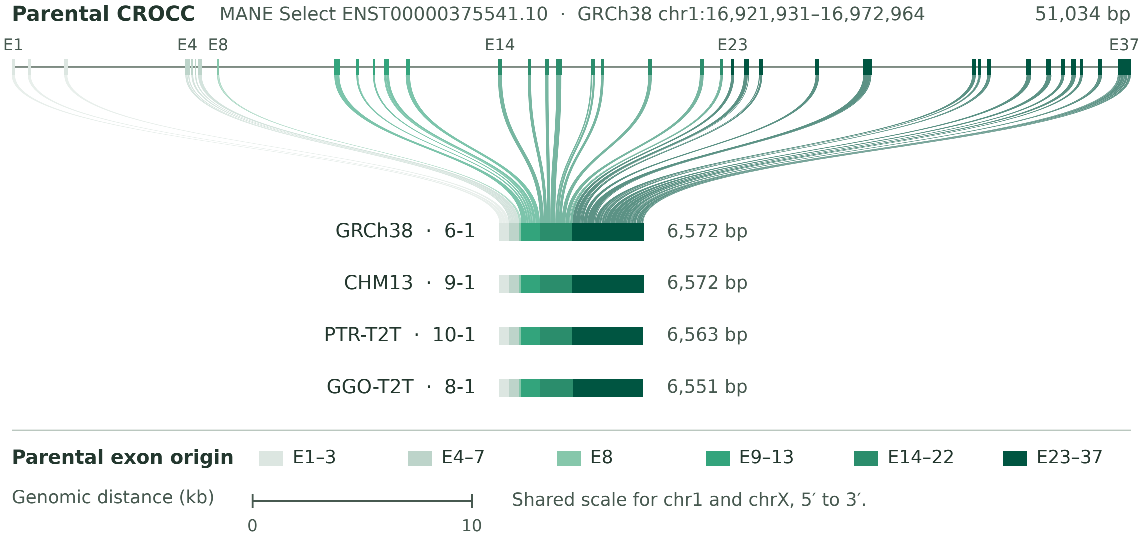


**Supplementary Figure S2. Genomic arrangement of the parental CROCC exons and their corresponding sequences at CROCCP1 loci.**

Ribbons connect the 37 exons of parental CROCC on chromosome 1 (6-4) to their counterparts at the X-linked CROCCP1 locus (6-1) in GRCh38. All loci are shown 5′ to 3′ at the same scale. The parental exons span 51,034 bp. The corresponding sequences span 6,551–6,572 bp at the four CROCCP1 loci and lack intervening parental introns, consistent with a retrocopy origin.

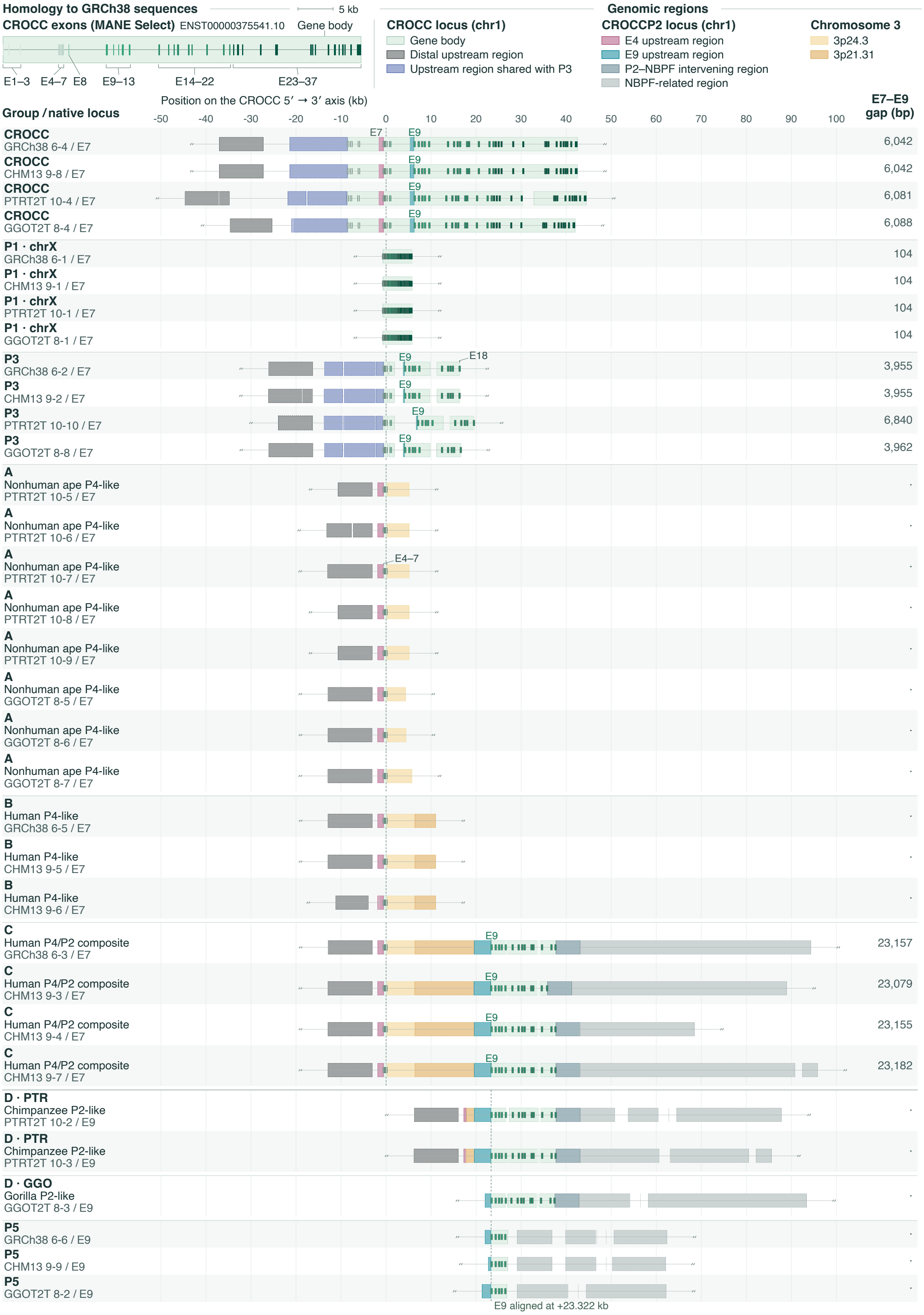

Homology to GRCh38 sequences
5 kb
CROCC exons (MANE Select) ENST00000375541.10
Gene body
E1–3
E4–7
E8
E9–13
E14–22
E23–37
Genomic regions
CROCC locus (chr1)
Gene body
Distal upstream region
Upstream region shared with P3
CROCCP2 locus (chr1)
E4 upstream region
E9 upstream region
P2–NBPF intervening region
NBPF-related region
Chromosome 3
3p24.3
3p21.31
Group / native locus
Position on the CROCC 5′ → 3′ axis (kb)
-50 -40 -30 -20 -10 0 10 20 30 40 50 60 70 80 90 100
E7–E9 gap (bp)
CROCC GRCh38 6-4 / E7 E7 E9 6,042
CROCC CHM13 9-8 / E7 E9 6,042
CROCC PTRT2T 10-4 / E7 E9 6,081
CROCC GGOT2T 8-4 / E7 E9 6,088
P1 · chrX GRCh38 6-1 / E7 104
P1 · chrX CHM13 9-1 / E7 104
P1 · chrX PTRT2T 10-1 / E7 104
P1 · chrX GGOT2T 8-1 / E7 104
P3 GRCh38 6-2 / E7 E9 E18 3,955
P3 CHM13 9-2 / E7 E9 3,955
P3 PTRT2T 10-10 / E7 E9 6,840
P3 GGOT2T 8-8 / E7 E9 3,962
A Nonhuman ape P4-like PTRT2T 10-5 / E7 ·
A Nonhuman ape P4-like PTRT2T 10-6 / E7 ·
A Nonhuman ape P4-like PTRT2T 10-7 / E7 E4–7 ·
A Nonhuman ape P4-like PTRT2T 10-8 / E7 ·
A Nonhuman ape P4-like PTRT2T 10-9 / E7 ·
A Nonhuman ape P4-like GGOT2T 8-5 / E7 ·
A Nonhuman ape P4-like GGOT2T 8-6 / E7 ·
A Nonhuman ape P4-like GGOT2T 8-7 / E7 ·
B Human P4-like GRCh38 6-5 / E7 ·
B Human P4-like CHM13 9-5 / E7 ·
B Human P4-like CHM13 9-6 / E7 ·
C Human P4/P2 composite GRCh38 6-3 / E7 E9 23,157
C Human P4/P2 composite CHM13 9-3 / E7 E9 23,079
C Human P4/P2 composite CHM13 9-4 / E7 E9 23,155
C Human P4/P2 composite CHM13 9-7 / E7 E9 23,182
D · PTR Chimpanzee P2-like PTRT2T 10-2 / E9 ·
D · PTR Chimpanzee P2-like PTRT2T 10-3 / E9 ·
D · GGO Gorilla P2-like GGOT2T 8-3 / E9 ·
P5 GRCh38 6-6 / E9 ·
P5 CHM13 9-9 / E9 ·
P5 GGOT2T 8-2 / E9 ·
E9 aligned at +23.322 kb

**Supplementary Figure S3. Genomic organization of all 33 CROCC-related loci across the four assemblies.**

Each row shows one locus, with colors and groups as in Figure 2A. Row labels indicate the alignment anchor (E7 or E9). A dot in the E7–E9 gap column indicates that one endpoint was not recovered (Figure 2C). Offset strips mark shared intervals. At chimpanzee CROCCP3 (10-10), the dashed outline indicates a competing placement of the distal region upstream of CROCC. The E7–E9 gap at this locus is 6,840 bp. Uncolored regions do not necessarily indicate deletions. All chromosome 1 duplicates retained portions of parental introns. At CROCCP1, we detected neither parental introns nor matches to the flanking sequences examined within 300 kb on either side. Both upstream regions were detected at CROCCP3 and neither at CROCCP5. An NBPF-related segment lies downstream of E9–E22 at all seven P2 loci. Separate alignments identified homologous sequences near each CROCCP5 locus.
