## Supplementary Methods for "Genomic structure and evolutionary diversification of human CROCC gene family"

#### M3. Exon homology analysis and paralog classification

##### Reference transcripts and local searches

We searched each of the 33 loci in the four genome assemblies using the full sequences of seven GRCh38 reference transcripts and the sequences of their 95 constituent exons (Supplementary Table S1A). The local searches included the long noncoding RNA ENST00000263511.8 at the CROCCP3 locus. This transcript was absent from the human cDNA collection used for the genome-wide search.

| BLASTN parameter | Local search setting |
| --- | --- |
| Software | BLAST+ 2.17.0 |
| Strands searched | Both |
| Word size | 7 |
| Maximum E-value for reporting hits | 10 |
| DUST and soft masking | Both disabled |

##### Evaluation of homologous segments

We split high-scoring segment pairs (HSPs) from full-length transcript searches at the exon boundaries of each reference transcript and evaluated the resulting segments together with hits from the individual exon searches.

We defined a paired position as an alignment column containing a nucleotide in both the reference and the target. The number of paired positions ($N_{\text{paired}}$) includes substitutions and excludes columns containing a gap in either sequence.

| Criterion | Requirement for inclusion |
| --- | --- |
| Paired positions | At least 35 |
| Nucleotide identity | Matches divided by all alignment columns, including gaps, ≥70% |
| E-value of the original HSP | ≤ 0.001 |
| Strand and order | Orientation consistent with the locus strand and segment order consistent between the two sequences |
| Overlap of adjacent segments | At most 10 nucleotides |

##### Segment selection and exon retention

Among compatible combinations of segments, we selected the one with the greatest total number of identical nucleotides after accounting for overlaps. We scored a parental CROCC exon as retained if a selected segment covered all or part of that exon. If no segment was selected, we scored the exon as unrecovered. This designation does not establish a genomic deletion.

The outermost positions of the selected segments homologous to parental exons defined the span of each locus (Supplementary Table S2). We did not adjust these boundaries using splice sites. We evaluated exon boundaries separately when reconstructing candidate transcripts (M7).

#### M4. Comparative analysis of genomic structures

##### Genomic reference intervals

We extracted reference sequences from the parental CROCC locus (Copy ID 6-4), the CROCCP2 locus (6-3) and its flanking regions, and two regions on chromosome 3 in GRCh38. Coordinates are 1-based and inclusive. E1–E37 refer to exons of the parental transcript ENST00000375541.10. P1–P5 denote CROCCP1–CROCCP5.

| Source | Component | GRCh38 coordinates | Length evaluated (bp) |
| --- | --- | --- | --- |
| CROCC | Entire gene | chr1:16,921,931–16,972,964 | 51,034 |
| CROCC | Distal upstream region | chr1:16,893,375–16,903,180 | 9,806 |
| CROCC | Upstream region shared with P3 | chr1:16,906,428–16,921,930 | 12,508 |
| P2 | Region upstream of E4 | chr1:16,657,233–16,658,561 | 1,329 |
| P2 | Region upstream of E9 | chr1:16,633,327–16,637,105 | 3,779 |
| P2 | Region between P2 and NBPF | chr1:16,613,563–16,618,968 | 5,406 |
| P2 | NBPF-related region | chr1:16,562,319–16,613,562 | 51,244 |
| Chromosome 3 | 3p24.3 | chr3:18,905,304–18,911,455 | 6,152 |
| Chromosome 3 | 3p21.31 | chr3:49,683,987–49,697,110 | 13,124 |

Of the 15,503 bp in the upstream region shared with P3, we evaluated the 12,508 bp with direct alignment support. The region upstream of E9 overlaps the segment homologous to E9 by 20 bp. Because components could overlap, we did not sum their lengths to estimate locus spans.

##### Genomic alignments

We used GRCh38 (GCA_000001405.29), T2T-CHM13 (GCA_009914755.4), chimpanzee (GCF_028858775.2) and gorilla (GCF_029281585.2). We compared all 406 pairs of the 29 chromosome 1 loci using minimap2 (2.30-r1287, -x asm20 -P -c --eqx). Comparisons with parental CROCC included the 28 pairs involving 6-4 and three additional alignments. We separately compared each of the four X-linked P1 loci with 6-4. We used BLASTN (2.16.0+) for local searches.

##### Alignment blocks, identity and repeats

We split genomic alignments at insertions or deletions of at least 2 kb. We calculated identity across all columns by dividing the number of matches by the total number of columns, including gaps. For identity at paired positions, we divided the same count by $N_{\text{paired}}$ (M3).

We used the RepeatMasker annotations for each assembly. A nonrepetitive pair required both bases in the same column to fall outside repeats. Where specified, we instead counted paired bases outside repeats separately on the reference and target. M5 describes the selection and comparison of the two chromosome 3 intervals.

##### Selection of parental and flanking sequences

##### Alignments to the parental gene

The 51,034-bp reference from E1 through E37 comprised 6,660 exonic and 44,374 intronic bases. On each chromosome in each assembly, we placed the boundary between adjacent loci midway between the nearest ends of their exon-homologous regions and excluded equidistant positions. We assessed identity across all columns of each split alignment or BLASTN HSP before restricting it to the reference interval and target locus. We then checked strand orientation and correspondence between exons with the same parental exon number.

| Step | Selection criteria |
| --- | --- |
| Long alignments | We required ≥1,000 columns and ≥85% identity across all columns. Within the region assessed, ≥100 pairs had to link corresponding exons and ≥100 pairs had to be nonrepetitive. |
| Local searches | At 16 loci, including all P1 loci and those with incomplete coverage by long alignments, we searched the exon-homologous region and 3 kb on each side with the entire parental gene (word size 7, DUST enabled, E-value $\leq 10^{-5}$). We applied the long-alignment criteria to qualifying HSPs on chromosome 1. |
| Short HSPs and introns | We required ≥40 columns, ≥85% identity across all columns, ≥30 pairs linking corresponding exons and ≥20 nonrepetitive pairs. To accept an intronic segment, we required exon support and ≥40 consecutive pairs in the same parental intron, including ≥20 nonrepetitive pairs, and ≥85% identity. For P1, this intron criterion also applied to long alignments. |
| Individual exon searches | We repeated searches with individual parental exons at eight loci with incomplete coverage. Both searches required ≥75% identity. The two searches had to reproduce ≥80 coordinate pairs for the same exon, covering ≥75% of the parental exon and ≥90% of paired positions in the single-exon HSP, with ≥40 nonrepetitive pairs. The whole-gene HSP also required ≥80 pairs for the same exon and ≥40 nonrepetitive pairs. We excluded a candidate if a nonoverlapping placement had ≥95% as many matches. |

If a reference or target base had conflicting partners, we removed the conflicting pairs from all candidates. We counted identical coordinate pairs once, prioritizing minimap2, then whole-gene BLASTN, then single-exon BLASTN.

##### Initial selection of flanking sequences

For the two upstream regions of parental CROCC and the regions upstream of E4 and E9 in P2, we required ≥1,000 columns, ≥85% identity across all columns, ≥1,000 paired positions within the region assessed and ≥200 nonrepetitive pairs. The alignment had to overlap a known placement in the same orientation or link corresponding exons at ≥100 positions with consistent flanking sequence order and orientation.

For the P2–NBPF interval, the NBPF-related region and the two chromosome 3 regions, we initially required ≥500 pairs and ≥200 nonrepetitive bases on each side, counted separately. We also required either ≥85% identity across all columns or ≥90% identity at paired positions with ≥75% of columns paired.

##### Additional evidence for flanking sequences

We retained established coordinate pairs. For each additional segment, we required two alignments to reproduce ≥100 reference–target coordinate pairs, including ≥50 nonrepetitive pairs. Identity had to reach ≥85% both at paired positions and across all columns of the interval assessed. For short segments, we also accepted ≥50 shared pairs, including ≥25 nonrepetitive pairs, with ≥95% identity if the same alignment linked corresponding exons at ≥100 positions in the expected orientation. We also checked for support from nonrepetitive sequence outside exons.

To assign a segment to a locus, we required ≥100 pairs linking corresponding exons in the expected orientation within the same alignment. We also accepted an isolated component if its orientation agreed with the established placement, the nearest exon-homologous region was unique, and a confirmed exon or other component occurred within 5 kb on each side in the expected order.

We excluded placements attributable to a neighboring copy and segments with competing placements. To extend an existing interval, we assessed the extension in a single alignment containing all previously accepted coordinate pairs.

### M5. Identification and comparative analysis of chromosome 3-related sequences

#### Candidate regions in the human CROCCP2 locus

At GRCh38 locus 6-3, we defined the intervening region as the 23,157 bp between the segments homologous to parental E7 and E9 (chr1:16,633,347–16,656,503). Unless otherwise indicated, coordinates refer to GRCh38 and are 1-based and inclusive. GENCODE release 49 annotates MST1P2 on the opposite strand from CROCCP2 within this region (chr1:16,645,622–16,650,289). This annotation prompted us to examine homology to MST1 on chromosome 3.

Using the genomic sequence of MST1 (chr3:49,683,947–49,689,474, minus strand) as the query, we searched 22 CROCC-related loci extended by 30 kb on each side with BLASTN (BLAST+ 2.17.0). We examined the matches within the intervening regions of the four human P2 loci (6-3, 9-3, 9-4 and 9-7). We also compared the positions of RNF123-related sequences (ENSG00000164068) from earlier transcript homology searches with the coordinates of each intervening region.

#### Interchromosomal segmental duplications

Guided by Supplementary Figure 3A of Dennis et al. (2017), we selected UCSC genomicSuperDups records overlapping the MST1L region in hg19 (chr1:17,030,001–17,150,000) with a match on chromosome 3. We converted both sets of coordinates using the hg19ToHg38 chain to distinguish the duplication near the standalone P4 locus (6-5) from the separate duplication at P2 (6-3).

| Region | hg19 chromosome 1 | hg19 chromosome 3 | GRCh38 record ID (Copy ID) |
| --- | --- | --- | --- |
| 3p24.3 | 17,077,489–17,083,667 | 18,946,796–18,952,947 | 2565 (6-5), 2564 (6-3) |
| 3p21.31 | 17,083,686–17,088,345 | 49,721,420–49,726,077 | 2566 (6-5), 2563 (6-3) |

The hg19 rows correspond to WGAC records 1467 and 1468, respectively. GRCh38 IDs refer to genomicSuperDups.

Dennis MY et al. (2017). The evolution and population diversity of human-specific segmental duplications. Nature Ecology & Evolution 1, 0069. doi:10.1038/s41559-016-0069

#### Chromosome 3 search and reference intervals

#### Definition of the search intervals

For 3p24.3, we combined the chromosome 3 intervals of five interchromosomal segmental duplications in T2T-CHM13 (SEDEF 901, 1087, 1116, 1179 and 1208). We mapped their union (chr3:18,909,063–18,915,219) to GRCh38 using the hs1-to-hg38 chain. For multiple mappings, we grouped mapped source bases by destination chromosome and chain ID and selected the combination with the most mapped bases.

For 3p21.31, we mapped the initial T2T-CHM13 interval (chr3:49,713,231–49,726,394) in the same way. We inspected gene annotations across the mapped region (chr3:49,683,947–49,697,110) and 80 kb on each side. We used the outermost boundaries of MST1 and RNF123 in GENCODE release 49 to define the interval. We extended both search intervals by 30 kb on each side.

| Region | Initial interval (GRCh38 chr3) | Search interval (GRCh38 chr3) | Query length |
| --- | --- | --- | --- |
| 3p24.3 | 18,905,299–18,911,455 | 18,875,299–18,941,455 | 66,157 bp |
| 3p21.31 | 49,683,947–49,721,532 | 49,653,947–49,751,532 | 97,586 bp |

##### Fixed reference intervals for comparison with CROCCP2 (Figure 2B)

We aligned each chromosome 3 query to 6-3 and its flanking sequence (chr1:16,588,969–16,687,232) using minimap2 (2.30-r1287, -x asm20 -P -c --eqx). The lowest and highest paired coordinates on chromosome 3 in each primary alignment defined the fixed reference interval. On chromosome 1, we counted bases between the nearest paired endpoints of the two alignments, excluding both endpoints.

| Region | Fixed reference (chr3) | Length (bp) | Target at 6-3 (chr1) | Paired bp |
|---|---|---|---|---|
| 3p24.3 | 18,905,304–18,911,455 | 6,152 | 16,650,295–16,656,474 | 6,129 |
| 3p21.31 | 49,683,987–49,697,110 | 13,124 | 16,637,106–16,650,276 | 13,071 |

We used the Ensembl release 113 MANE Select transcripts for MST1 (ENST00000449682.3) and RNF123 (ENST00000327697.11). From the same genomic alignment, we mapped their exons, introns and the intervening 82 bp (chr3:49,689,475–49,689,556) to 6-3.

##### BLASTN settings

| Query and purpose | Word size | DUST | Soft masking | Max. E-value |
|---|---|---|---|---|
| Genomic MST1 against 22 loci | 9 | On | On | 0.001 |
| Partial RNF123 sequence for additional support | 7 | Off | Default | 0.001 |
| Fixed intervals for locus verification | 7 | Off | Off | $10^{-8}$ |
| Fixed and extended intervals for control searches | 11 | On | On | $10^{-8}$ |

We used BLAST+ 2.16.0 for RNF123 and the fixed and extended intervals. For the 178-bp RNF123 query (chr3:49,697,045–49,697,222), a supporting hit required ≥40 paired positions and ≥85% identity across all columns, including gaps. We used genomic alignments to determine the structure in Figure 2B and the lengths in Figure 2D.

#### Locus assignment and quantification of homology

##### Selection of alignments for the 18 P2 and P4 loci (Figure 2D)

We examined all 29 chromosome 1 loci across the four assemblies, comprising 18 P2 and P4 loci and 11 controls. For each locus, we searched both strands of the exon-homologous region and 300 kb on either side using each fixed interval as a query in minimap2 and BLASTN.

We split alignments at insertions or deletions of ≥2 kb. A placement was eligible only if the exon-homologous region of the locus under consideration was uniquely closest in that assembly and lay within 12 kb of the placement.

The two methods had to agree on orientation and share at least 100 reference–target coordinate pairs. At least 50 shared pairs had to fall outside RepeatMasker annotations on both sequences. For each method, identity had to reach 85% both at paired positions and across all alignment columns, including gaps.

##### Counting paired bases and testing assignment stability

When several placements qualified, we ranked them first by the number of shared coordinate pairs and then by the number of shared nonrepetitive pairs. In the selected primary minimap2 alignment, we counted each reference position paired with a target nucleotide once. We did not sum counts across alternative placements. We recorded the homologous segment as not detected (ND) if no qualifying placement could be assigned to it, even if short homologous sequences were present.

We checked the stability of endpoints and locus assignments using the extended search intervals and direct comparisons between copies. We repeated the assessment with different minimum counts of shared and nonrepetitive pairs (100 and 50, or 50 and 25, respectively) and minimum identity thresholds of 85%, 90% and 95%.

##### Order and spacing of the two intervals in human P4 and P2

We assessed the order and spacing of the 3p24.3 and 3p21.31 matches at three standalone P4 loci (Group B) and four composite P4–P2 loci (Group C). For each of these seven human loci, we extracted the nearest paired endpoints on chromosome 1 from the primary alignments used in Figure 2D.

We ordered the intervals from 5′ to 3′ according to the locus strand (Supplementary Table S2). Coordinates decrease in this direction on the minus strand. We calculated the spacing as the absolute difference between the two 1-based endpoint coordinates minus one, excluding both endpoints.

Supplementary Table S3 reports reference endpoints on GRCh38 chromosome 3, target endpoints on chromosome 1 of each assembly and paired base counts for the 18 P2 and P4 loci. It also reports the spacing between intervals at the seven human loci with both intervals.

##### Fraction of the E7–E9 intervening region covered at locus 6-3

We verified that the two primary alignments did not overlap within the intervening region of GRCh38 CROCCP2. We added their paired base counts (6,129 + 13,071 = 19,200 bp) and divided by the length of the intervening region (23,157 bp). The resulting percentage was 82.9%. The counts included substitutions and excluded gaps.

#### M6. Analysis of putative regulatory sequences

##### Selection of a candidate regulatory region

We examined the 100 kb immediately upstream of the first exon (E1) of the parental CROCC MANE Select transcript (ENST00000375541.10) at GRCh38 locus 6-4. We retrieved overlapping regulatory regions and their predicted target associations from GeneHancer v4.8 in the UCSC Genome Browser. Matching the regulatory region IDs across these records identified 17 regions with CROCC among their predicted targets.

For Figure 2E, we selected GH01J016894 (chr1:16,894,795–16,897,575). This interval lies entirely within the distal upstream region of parental CROCC (chr1:16,893,375–16,903,180) and overlaps H3K27ac peaks in both samples listed below. GeneHancer classified GH01J016894 as a Promoter/Enhancer and designated its association with CROCC as Double Elite based on transcription factor coexpression and genomic distance.

##### Overlap with H3K27ac peaks at the parental locus

We used the UCSC ENCODE4 tracks and the corresponding ENCODE H3K27ac ChIP-seq pseudoreplicated peaks for two human samples (GRCh38). For each sample, we intersected the BED intervals with the candidate region at the parental locus. Peak height did not enter the analysis.

| Human sample | Experiment | UCSC bigBed for display | BED for analysis |
| --- | --- | --- | --- |
| Adult frontal cortex (area 46) | ENCSR016XBE | ENCFF186MDZ | ENCFF860MVH |
| Neurospheres derived from the ganglionic eminence at 15 weeks of gestation | ENCSR379WXM | ENCFF768LFO | ENCFF886NZJ |

##### Definition of the upstream interval at each locus

At each locus, we selected the segment homologous to the lowest-numbered parental exon and used its most 5′ paired base as the anchor. We extracted 100,000 bp upstream, excluding the anchor, toward lower coordinates on the plus strand and higher coordinates on the minus strand. This procedure did not assume a transcription start site for any copy.

| Assembly | Copy ID | Strand | Exon | Anchor (bp) | Upstream 100 kb (chr1) |
| --- | --- | --- | --- | --- | --- |
| GRCh38 | 6-4 | + | E1 | 16,921,931 | 16,821,931–16,921,930 |
| GRCh38 | 6-3 | − | E4 | 16,657,232 | 16,657,233–16,757,232 |
| T2T-CHM13 | 9-3 | − | E4 | 16,117,417 | 16,117,418–16,217,417 |
| T2T-CHM13 | 9-4 | − | E4 | 16,284,708 | 16,284,709–16,384,708 |
| T2T-CHM13 | 9-7 | + | E4 | 16,559,581 | 16,459,581–16,559,580 |
| Chimpanzee | 10-2 | − | E9 | 209,603,276 | 209,603,277–209,703,276 |
| Chimpanzee | 10-3 | + | E9 | 209,717,806 | 209,617,806–209,717,805 |
| Gorilla | 8-3 | + | E9 | 218,414,768 | 218,314,768–218,414,767 |

Coordinates are 1-based and inclusive on chromosome 1 of each assembly. We added one to each BED start and retained the BED end. Locus 6-4 is parental CROCC. The other seven loci are P2 loci.

#### Assignment and retention of GH01J016894

##### Selection of alignment blocks

We split the minimap2 (asm20) alignments between parental CROCC and each target locus (M4) at insertions or deletions of ≥2,000 bp. Within each block, we selected coordinate pairs with a reference base in GH01J016894 and a target base in the upstream 100 kb of the locus. We did not sum counts across blocks.

A block required at least 200 pairs outside RepeatMasker annotations on both sequences across the entire block. It also had to meet at least one of the following conditions.

1. The alignment orientation agreed with the locus strand, and at least 100 pairs in the block linked exons with the same parental exon number.
2. At least 100 reference–target coordinate pairs matched those in an alignment assigned to this locus in M4 for either the distal upstream region or the upstream region shared with P3.

The nonrepetitive sequence requirement applied to the entire block. Within a selected block, paired positions in repeats also contributed to the retention estimate.

##### Sequence retention and nucleotide identity

We calculated retention (R) and identity at paired positions (I) as percentages.

$$R = \frac{N_{paired}}{L_{ref}} \times 100 \qquad I = \frac{N_{identical}}{N_{paired}} \times 100$$

$L_{\text{ref}}$ is the full reference length (2,781 bp for GH01J016894), $N_{\text{paired}}$ is the number of paired positions defined in M3, and $N_{\text{identical}}$ is the number of those positions with identical bases. The denominator for retention includes reference bases without a paired target base.

At GRCh38 locus 6-3, 2,758 of the 2,781 reference bases were paired, and 2,666 of these pairs were identical. Retention was 99.17% (2,758/2,781) and identity was 96.66% (2,666/2,758).

##### Candidate ranking and ambiguous assignments

We withheld assignment if a placement overlapped another copy’s exon-homologous region or if the same block contained ≥100 pairs linking corresponding exons of another copy. We also withheld self-alignments of the GRCh38 parental locus that fell within another locus’s upstream interval.

We classified eligible candidates with $R \geq 80\%$ and $I \geq 85\%$ as high coverage and all others as partial matches. We prioritized high coverage. Within each class, we ranked candidates by the number of paired positions, then identical positions, then pairs linking corresponding exons. Both classes counted as detections.

We withheld assignment if the top candidate and another eligible candidate occupied nonoverlapping target intervals and each covered ≥80% of the reference interval. When the same candidate region mapped upstream of multiple loci in one assembly, we also withheld placements for which overlap with another locus accounted for ≥50% of the placement’s paired bases. If we found no paired positions in the upstream 100 kb, we recorded the sequence as undetected. We did not infer a deletion.

#### M7. Reconstruction of paralog-specific exon structures

##### Reference transcripts and search regions

For the six GRCh38 loci, we used reference exon boundaries from Ensembl release 113 (Supplementary Table S1A). For the 27 loci in the other three assemblies, we compared genomic sequences around exon boundaries. At each of the four P3 loci, we extended the local search by 10 kb on both sides to examine the long terminal exon of the primary reference transcript ENST00000263511.8.

##### Inference of exon boundaries from genomic sequence

We used qualifying HSPs from M3 on the same strand and within 110 nt of a reference exon boundary nucleotide to estimate its position in the target genome. We searched 135 bp on either side of each estimate and merged overlapping search windows. Within these windows, we locally aligned the GRCh38 boundary nucleotide and 100 bp of flanking sequence on each side.

| Parameter | Scoring or selection rule |
| --- | --- |
| Nucleotide score | Match +2, mismatch −3 |
| Gap penalties | Linear −4, or affine with opening −6 and extension −1 |
| Boundary flanks | At least 15 matches in the nearest 25 alignment columns on each side of the boundary |
| Entire alignment | At least 60 matches and ≥70% nucleotide identity |
| Other copies | No overlap with the span of another copy |

Under the linear gap penalty, an alignment pairing the boundary nucleotide had to achieve the highest score in its search window. We considered the placement ambiguous if several positions tied for the highest score or if an alignment omitting the boundary nucleotide tied for that score. A qualifying placement in another window within two points of the best score also counted as a competing placement. We checked whether both linear and affine penalties uniquely supported the same position.

##### Evaluation of alternative splice junctions

Starting from the initial local BLASTN placements, we searched separately for candidate donor and acceptor sites of adjacent reference exons within ±12 bp and ±30 bp. For each candidate, we examined the splice-site motifs and joined 20 exonic nucleotides from each side of the junction. We compared the resulting 40-nt sequence with the reference junction sequence.

We compared these results with the genomic alignments around the boundaries. Neither a canonical splice motif nor the length of an open reading frame (ORF) alone determined boundary selection.

We used RefSeq annotations as additional evidence for same-strand exons and junctions in T2T-CHM13 (RS_2025_08), chimpanzee (RS_2026_05) and gorilla (RS_2025_04).

#### Partial structures and alternative splice models

##### Limits on exon concatenation

We extracted genomic segments in reference exon order and reverse-complemented minus-strand sequences. We did not join sequences across unrecovered exons, reversals in exon order or unsupported splice junctions.

The exon numbers below refer to the reference transcript of each paralog. They are distinct from the parental CROCC exon labels E1–E37 used in the genomic comparisons.

| Locus (Copy ID) | Treatment of the partial structure |
| --- | --- |
| T2T-CHM13 P2 (9-3) | The segment partially homologous to exon 17 lay within exon 10. We did not use it twice or join exons 16 and 18 directly. |
| Chimpanzee P2 (10-2 and 10-3) | We used the partial structure corresponding to exons 5–18 because exons 1–4 were unrecovered. |
| Chimpanzee P3 (10-10) and gorilla P3 (8-8) | The 5′ boundary of exon 13 was unresolved. We evaluated the ORF from the reference start codon within exons 1–12. |

##### Alternative acceptors in gorilla CROCCP2 (8-3)

We compared two models for the exon 11–12 junction that differed in the start position of exon 12. The coordinates below are 1-based positions on gorilla chromosome 1. The start and stop codons occupied the same genomic positions in both models.

| Junction | Exon 12 start | Junction matches | ORF length | Use |
| --- | --- | --- | --- | --- |
| GT–GG | 218,421,392 | 39/40 nt | 111 aa | Primary comparison |
| GT–AG | 218,421,398 | 26/40 nt | 109 aa | Alternative model |

With affine gap penalties, position 218,421,392 was the unique highest-scoring position for all three flank lengths tested (50, 100 and 150 bp on each side). With the linear penalty, the adjacent position 218,421,391 tied for the highest score. We therefore did not consider the boundary uniquely supported under both scoring schemes.

We also considered agreement with the reference junction sequence when selecting the 111-aa model for the primary comparison. The splice junction used in vivo remains unresolved.

##### Five-exon models of CROCCP5

Figure 3A uses the model based on GRCh38 reference exon boundaries. For the same three loci, the right panel of Figure 3B and Figure 3D use an alternative model in which all four junctions are GT–AG. Supplementary Table S1B lists the ORF start positions and lengths for both models and distinguishes the ORF used for sequence comparison from the one used only for residue numbering in Figure 3D.
